# IFIT1 Binds Cellular RNAs at Introns and 5′UTRs with Distinct Effects on RNA Abundance and Translation

**DOI:** 10.64898/2026.12.17.774670

**Authors:** Samantha Lisy, Katherine Rothamel, Marcin Sajek, James Marks, Stephen Clarke, Yelena Perevalova-Pinzul, Andrea Ascura, Emily Peak, Sara Bottome, Neelanjan Mukherjee, Sezen Meydan, Manuel Ascano

## Abstract

Characterized as a cytoplasmic effector that blocks translation by binding incompletely capped viral RNA, interferon-induced protein with tetratricopeptide repeats 1 (IFIT1) is among the most strongly induced interferon-stimulated genes, even in the absence of infection. Yet whether IFIT1 engages cellular RNA, and with what consequences, is undefined. Transcriptome-wide mapping of cellular IFIT1 binding in immune-stimulated THP-1 monocytes revealed that most binding sites fall on RNA polymerase II transcripts. Within mRNA, binding was primarily at introns, and exonic binding was concentrated at the 5′UTR. Ribosome profiling and RNA sequencing of *IFIT1* knockout cells showed that the consequences of IFIT1 loss track with binding location rather than with binding status alone. Intron-bound mRNAs were the most affected when RNA abundance changes were coupled to changes in ribosome occupancy–both decreased relative to unbound mRNAs upon IFIT1 loss, along with a disproportionate loss of intronic signal. Conversely, mRNAs bound at the 5′UTR, the site predicted by the viral model as the location of translational regulation, showed no global change in translation efficiency. Among mRNAs with no translational regulation, 5′UTR-bound mRNAs showed reduced RNA abundance with no change in the intron-exon ratio. IFIT1 thus engages cellular mRNAs in a manner distinct from the cap-dependent translational repression described on viral RNA, with its strongest regulatory signature at intronic sites.

## Introduction

Innate immune activation requires the rapid detection of infection and coordinated post-transcriptional control of gene expression (Thompson et al. 2014). Interferon-stimulated genes (ISGs), a rapidly upregulated class, include numerous RNA-binding proteins (RBPs) that act as sensors, restriction factors, or regulators of cellular and viral RNA (vRNA) metabolism (Turner and Diaz-Munoz 2018; Lisy et al. 2021). Among these, interferon-induced protein with tetratricopeptide repeats 1 (IFIT1) is one of the most robustly induced (Pichlmair et al. 2011; Diamond 2014; Abbas et al. 2017). Though primarily characterized for its antiviral functions, IFIT1 is also induced in pathogen independent inflammatory contexts, including cancer and autoimmunity, where it has been implicated in cellular gene regulation (John et al. 2018; Pidugu et al. 2019a; Pidugu et al. 2019b; Franco et al. 2023; Wu et al. 2023; Parsyan et al. 2025; Huang and Shi 2026)

IFIT1 is best known for binding incompletely modified vRNA 5′ ends, thus suppressing translation by sequestering these RNAs from the translation initiation machinery (Pichlmair et al. 2011; Habjan et al. 2013; Abbas et al. 2017) IFIT1 recognizes 5′-triphosphorylated RNA and binds most strongly to capped RNA lacking 2′-O-methylation of the first transcribed nucleotide (cap 0), among other pathogen- and damage-associated features (Pichlmair et al. 2011; Habjan et al. 2013; Kumar et al. 2014; Abbas et al. 2017). In contrast, 2′-O-methylation of the first transcribed nucleotide (cap 1) or first two nucleotides (cap 2) canonically mark RNA as “self” and are associated with reduced IFIT1 binding (Kumar et al. 2014; Abbas et al. 2017). Because cellular mRNAs are predominantly cap 1 or cap 2, this discrimination has generally been taken to mean that IFIT1 does not bind cellular RNA. Yet this model rests largely on in vitro studies of vRNA. In cells, IFIT1 has been shown to associate with a subset of interferon-stimulated mRNAs and represses their translation when cap 1 methylation is lost (Williams et al. 2020). Its heterodimerization partners have also been linked to cellular RNA regulation; IFIT2 binds cellular mRNAs, predominantly in AU-rich 3′UTR regions, and enhances their translation (Fleith et al. 2018; Tran et al. 2020), whereas the IFIT2–IFIT3 heterodimer inhibits translation of mRNAs with short 5′UTRs (Fleith et al. 2018; Glasner et al. 2025). These two studies did not examine IFIT1 directly.

Where IFIT1 encounters cellular RNA is equally unresolved. Although IFIT1 is generally described as cytoplasmic, a nuclear pool of IFIT1 has been reported in differentiated THP-1 cells (John et al. 2018). If IFIT1 engages mRNAs before export, its substrates would include pre-mRNA, and its binding would not be confined to the mature 5′ end that defines its interaction with viral RNA. No transcriptome-wide survey of IFIT1 binding to cellular RNA has been reported, leaving its cellular substrates, the positions it occupies on them, and the consequences of that binding unknown.

Here we map IFIT1 binding sites on cellular RNA in immune-stimulated THP-1 monocytes using decapping PAR-CLIP (PAR-dCLIP), which recovers transcripts bound at protected 5′ termini that are otherwise inert to the adapter ligation that conventional CLIP requires (Lisy et al. 2024). Using *IFIT1* knockout (*IFIT1*_KO_) and wild-type (WT) cells, we then integrate these sites with ribosome profiling and RNA sequencing to identify hallmarks of the mRNA populations that are regulated by IFIT1 binding and computationally infer whether regulation occurs at the level of pre-mRNA or mature mRNA. We find that IFIT1 binds cellular mRNAs predominantly within introns, with exonic binding concentrated in 5′UTRs. If IFIT1 engages cellular mRNAs as it does viral RNA, the consequences of its loss should concentrate most strongly at these 5′UTR sites. Instead, the consequences depend on binding location. Intron-bound mRNAs whose changes in ribosome occupancy are proportional to their changes in RNA levels show reduced signal in each upon IFIT1 loss. The decrease in RNA is disproportionately intronic, implying that this regulation occurs on unspliced RNA. In contrast, 5′UTR-bound mRNAs show reduced RNA abundance that is not reflected in translation or in the balance between pre-mRNA and mature mRNA. Beyond the mRNAs it binds, IFIT1 loss broadly reshapes inflammatory and ribosomal gene programs, indicating that IFIT1 influences cellular gene expression at more than one level.

## Results

### IFIT1 binds cellular RNA

Under basal conditions, IFIT1 is expressed at negligible levels, and studying its function therefore requires an immune-activated cellular context (Chebath et al. 1983; Fensterl and Sen 2011; Vladimer et al. 2014). To investigate IFIT1’s role on cellular RNA independent of viral infection, we stimulated cells with cyclic GMP-AMP (cGAMP), a pathogen-independent STING agonist that engages both pathogen-derived and endogenous nucleic acid sensing to drive an interferon regulatory factor-3 (IRF3)-dependent immune response (Ablasser et al. 2013; Wu et al. 2013; Liu et al. 2015; Jefferies 2019; Rothamel et al. 2021). In cGAMP-stimulated THP-1 monocytes, IFIT1 ranked 31 out of 4,325 differentially upregulated mRNAs with a significant adjusted p value (total n=12,909), placing it among the top 1% of upregulated genes (Figure 1A), consistent with its established role as a robustly induced ISG. To first determine whether IFIT1 can directly associate with cellular RNA, we performed an unbiased RNA pull-down on immune-stimulated 4-thiouridine (4SU)-crosslinked HEK293 lysates overexpressing FLAG-HA-IFIT1 using solid phase purification and reverse immobilization beads, which is done under protein denaturing conditions (Kim et al. 2020). FLAG-HA-IFIT1 enriched specifically in 4SU-containing samples (Figure 1B), demonstrating UV crosslink-dependent RNA association and establishing IFIT1 as a cellular RNA-binding protein. Control proteins behaved as expected: ELAVL1, a bona fide RBP, was recovered, whereas tubulin was not (Figure 1B) (Ma et al. 1996; Mukherjee et al. 2011; Rothamel et al. 2021). Furthermore, we observed an enrichment of FLAG-HA-IFIT1 in cGAMP-stimulated samples relative to unstimulated samples, indicating that immune activation expands IFIT1 association with RNA (Figure 1B). These observations, in conjunction with the IFIT1 expression data, led us to exclusively focus on the immune-stimulated state in subsequent experiments. Having confirmed that IFIT1 associates with cellular RNA, we next sought to identify the bound transcripts at the transcriptome-wide scale, using PhotoActivatable Ribonucleoside-enhanced Crosslinking and Immunoprecipitation (PAR-CLIP) to map binding sites at nucleotide resolution.

**Figure 1.**
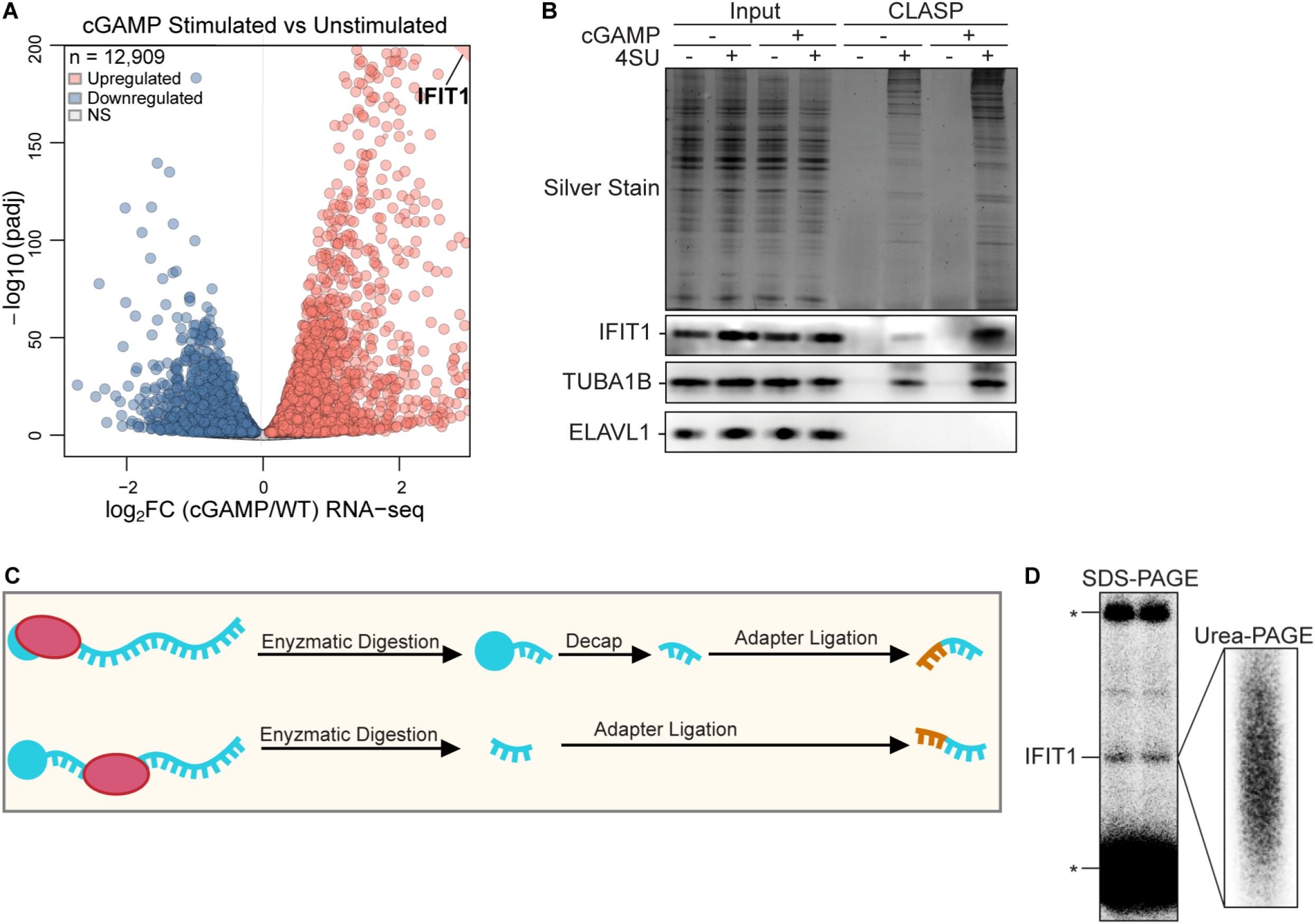
IFIT1 binds cellular RNA and is recovered from immune-stimulated cells by PAR-dCLIP. (A) Volcano plot of RNA-seq differential expression in cGAMP-stimulated versus untreated WT THP-1 cells (n = 12,909 transcripts; 2 biological replicates per condition). IFIT1, denoted in the corner, is out of bounds (log₂FC = 5.2, padj < 1e-300). Significance thresholds: padj ≤ 0.05. Salmon upregulated upon cGAMP stimulation (n = 4,325); blue, downregulated upon cGAMP stimulation (n = 3,301); not significant (NS, n = 5,283). (B) Crosslink-and-solid-phase-purification (CLASP) of FLAG-HA-IFIT1 from HEK293. Cells were treated with or without cGAMP and 4-thiouridine (4SU). Input, total lysate before purification; CLASP, purified fraction. Silver stain (top) shows total protein. Western blots (bottom) were probed for FLAG-HA-IFIT1 (anti-HA, 56 kDa), the RNA-binding positive control ELAVL1 (36 kDa), and the negative control TUBA1B (50 kDa). (C) Schematic of PAR-dCLIP (top) compared with conventional PAR-CLIP (bottom). In PAR-dCLIP, a decapping step after enzymatic digestion converts capped RNA 5′ ends into substrates for adapter ligation. In conventional PAR-CLIP (bottom), enzymatic digestion alone generates the ligation substrate. (D) Autoradiograph of IFIT1 PAR-dCLIP from cGAMP-stimulated THP-1 cells expressing doxycycline-inducible FLAG-HA-IFIT1. Left, SDS-PAGE of the crosslinked immunoprecipitated ribonucleoprotein (RNP) complexes; the IFIT1 band is indicated. Asterisks indicate nonspecific radioactive signal: top, wells of the gel; bottom, diffused radioactive phosphate. Right, isolated IFIT1-associated RNA from the excised and decapped RNP, resolved by urea-PAGE.

Initial PAR-CLIP attempts, however, produced modest radioactive RNA signal from the IFIT1 ribonucleoprotein complexes (Supplemental Figure 1A). We reasoned that this reflected a fundamental incompatibility between conventional CLIP and IFIT1’s cap-binding model. RNAs engaged by IFIT1 at the 5′ m7G cap would be protected at their termini, retaining ligation-incompatible cap structures and rendering them inert to standard library preparation (Mahat et al. 2016). To address this, we developed decapping PAR-CLIP (PAR-dCLIP), a modified protocol that incorporates a decapping step prior to adapter ligation, allowing capture of previously occluded 5′ termini (Figure 1C) (Lisy et al. 2024). PAR-dCLIP performed in cGAMP-stimulated THP-1 cells overexpressing FLAG-HA-IFIT1 produced a robust IFIT1-associated radioactive signal in both the ribonucleoprotein complex in SDS-PAGE and in the purified RNA fraction (Figure 1D; Supplemental Figure 2A), confirming that IFIT1 binds cellular RNA and thus enabling transcriptome-wide target identification.

### IFIT1 Predominantly Binds Pol-II RNA at Introns and at the 5′UTR of Exons

To identify the IFIT1-bound transcripts, we sequenced the PAR-dCLIP-isolated RNA. Two biological PAR-dCLIP replicates were processed through an updated PAR-PIPE pipeline (PARpipe2 v0.2) using the GRCh38 primary assembly and GENCODE v45 basic annotation (Corcoran et al. 2011; Mukherjee et al. 2019; Mudge et al. 2025). Of approximately 106 million raw input reads, ∼46 million (44%) passed adapter trimming and length filtering (Supplemental Table 1). These collapsed to ∼14.5 million reads, of which 11.3 million (78%) mapped to 57,054 binding site clusters; 29,936 clusters carried an annotation spanning 18,370 transcripts (Supplemental Table 1). Filtering for a non-negative T-to-C conversion specificity score yielded 10,037 binding sites across 7,632 transcripts; of these, 5,171 binding sites and 3,405 transcripts (45%) mapped to mRNAs (Supplemental Tables 1 and 2, Figure 2A).

**Figure 2.**
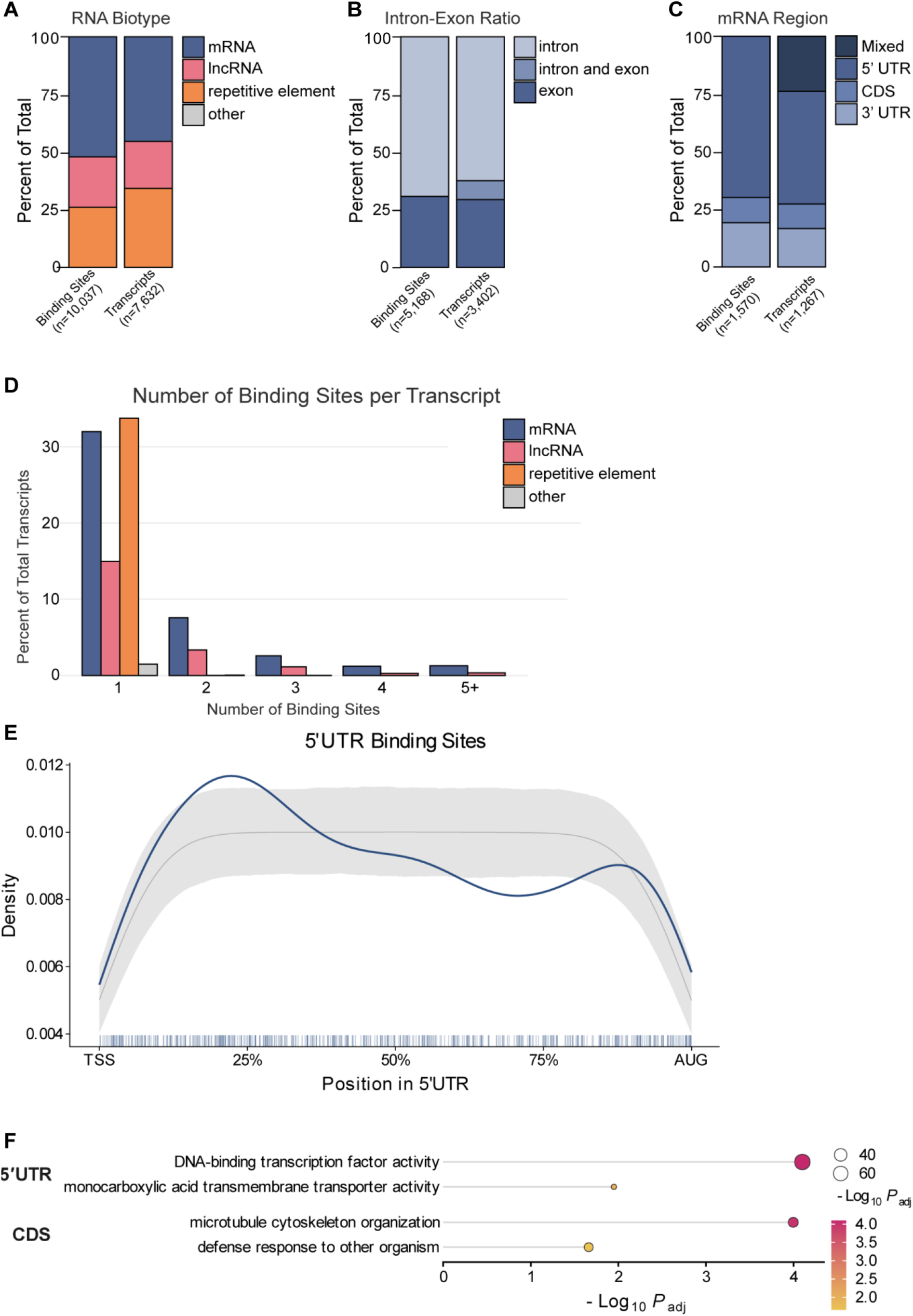
IFIT1 predominantly binds RNA polymerase II-derived transcripts with exonic enrichment at the 5′UTR. (A) Stacked bar charts showing the percentage of PAR-dCLIP binding sites (left; n = 10,037) and bound transcripts (right; n = 7,632) by RNA biotype: mRNA (n = 5,171 sites; 3,405 transcripts), lncRNA (n = 2,163; 1,532), repetitive element (2,579; 2,577) and remaining identified RNA categories (other; 124; 118, across 17 biotypes listed in Supplemental Table 2). (B) Intron and exon distribution of mRNA binding sites (left; n = 5,168) and bound mRNAs (right; n = 3,402): intron (n = 3,598 sites; 2,135 transcripts), exon (n = 1,570; 975) and both intron and exon (n = 292). 3 binding sites, in 3 transcripts, had no mRNA region annotation and were excluded. (C) Distribution of exonic binding across 5′UTR, CDS and 3′UTR for binding sites (left; n = 1,570) and transcripts (right; n = 1,267): 5′UTR (n = 1,094 sites; 616 transcripts), CDS (n = 159; 126), 3′UTR (n = 317; 213) and mixed (transcripts with sites in more than one mRNA region, n = 312). (D) Number of binding sites per transcript, shown as the percentage of bound transcripts within each RNA biotype (n = 7,632 transcripts: mRNA 3,405; lncRNA 1,532; repetitive element 2,577; other 118). (E) Metagene analysis of IFIT1 binding sites across the 5′UTR (n = 533 sites). Position is the distance from the transcription start site as a percentage of the RCAS-defined genomic 5′UTR span of the Ensembl canonical transcript, from 0% (TSS) to 100% (start codon). Blue line, observed kernel density; gray line and band, mean and 95% interval of a null distribution from 5,000 uniform positional shuffles. Individual sites are denoted as dashes above the x axis. Of 1,094 sites annotated as 5′UTR, 561 fell outside the canonical transcript’s TSS-to-start-codon span and were excluded. (F) Gene ontology enrichment for PAR-dCLIP mRNAs bound exclusively in the 5′UTR (n = 616) or CDS (n = 126). Terms from two analyses are combined: length-corrected enrichment against an expressed-mRNA background (goseq) and uncorrected enrichment against all T-C filtered PAR-dCLIP-bound targets (enrichGO). Within each region, significant terms from both analyses were pooled and grouped by shared genes, and the two most significant groups are shown, each represented by its most significant term. Dot position and color, −log₁₀ adjusted p of the representative term; dot size, number of target genes in the term. All terms, their groups and their source analysis are in Supplemental Table 7.

mRNAs were the dominant RNA species and together with lncRNAs, which comprised approximately one-fifth of the dataset, indicate that RNA polymerase II-derived transcripts account for about two-thirds of all IFIT1 binding sites and transcripts (Figure 2A; Supplemental Table 2). Repetitive elements were the second most abundant category (26% of binding sites and 34% of transcripts) (Figure 2A, Supplemental Table 2), and all remaining RNA types together amounted to less than 2% of total binding sites (Figure 2A, Supplemental Table 2). We focused subsequent analyses on mRNAs because they are the primary substrate through which IFIT1 binding can be linked to gene-regulatory outcomes. By contrast, lncRNAs are not typically translated, and repetitive elements are difficult to reliably annotate with short-read libraries (Guttman et al. 2013; Lanciano and Cristofari 2020).

Approximately 70% of mRNA binding sites were intronic (Figure 2B, Supplemental Table 3). Although high intronic occupancy is more characteristic of nuclear RNA-binding proteins and splicing factors, IFIT1 has been detected in the nucleus (John et al. 2018), and intronic binding may additionally reflect association with pre-mRNA prior to splicing, either of which may account for this observation. Among exonic binding sites, the 5′UTR contained 70% of sites and 49% of transcripts (Figure 2C, Supplemental Table 4), consistent with the established model of IFIT1 as a 5′ cap-proximal binder and mirroring the exonic binding patterns reported for RBPs involved in translational regulation, including eIF3e and the IFIT2/3 heterodimer (Pichlmair et al. 2011; Habjan et al. 2013; Lee et al. 2015; Abbas et al. 2017; Glasner et al. 2025). The 3′UTR accounted for 20% of binding sites and 17% of transcripts (Figure 2C, Supplemental Table 4). The CDS comprised ∼10% of both exonic binding sites and transcripts (Figure 2C, Supplemental Table 4). Approximately 25% of exon-bound transcripts contained binding sites spanning more than one mRNA region (n = 312; Figure 2C, Supplemental Table 4). Of these, 94% contained an intronic binding site, and 70% of those were also bound at the 5′UTR (Supplemental Table 4). Most transcripts, however, across all RNA types contained only a single binding site (Figure 2D).

A metagene analysis of binding site positions within the 5′UTR, performed against a randomized null distribution (5,000 shuffles), revealed enrichment at approximately the first 25% of the 5′UTR and a depletion at 75% of the 5′UTR (Figure 2E). The concentration of exonic binding within the 5′UTR predicts that if IFIT1 regulates cellular mRNAs through this region, the functional consequences of IFIT1 loss could localize to 5′UTR-bound mRNAs.

Binding sites were marginally GC-depleted relative to the remainder of the same region of the same gene in all binding site categories other than the 3′UTR, but GC-enriched in every category once uridine was excluded to correct for 4SU incorporation bias (Supplemental Table 5). De novo motif discovery using STREME (MEME Suite) was performed independently on mRNA (n=5,168), lncRNA (n=2,163), and repetitive-element (n=2,579) binding sites (Supplemental Table 6), each against random-window region-matched and dinucleotide-shuffled backgrounds (Bailey 2021). The most significant motif was KUGRW, identified in mRNA binding sites against the random-window region-matched background (E=5 x 10⁻¹⁸, n=2,524 sites, Supplemental Figure 2B). The KUGRW motif frequency did not differ across RNA types, mRNA regions, or binding-site count categories (Supplemental Table 6).

A length-corrected gene ontology analysis of the full IFIT1-bound target set against a matched RNA-seq background did not yield significant functional enrichment (Young et al. 2010). To explore whether binding at specific mRNA regions might reflect distinct functional targeting, we performed enrichment analyses against both the matched RNA-seq background and the T-C filtered PAR-dCLIP target background, stratified by binding location (Yu et al. 2012). mRNAs bound exclusively at the 5′UTR showed the most consistent enrichment, with both backgrounds converging on RNA polymerase II-specific transcription factor activity (Figure 2F, Supplemental Table 7). The T-C filtered analysis further revealed a broader signature of 12 additional transcriptional regulation terms, suggesting that IFIT1 binding at the 5′UTR may preferentially affect transcriptional regulatory proteins (Figure 2F). mRNAs bound at the 5′UTR were also enriched for monocarboxylic acid transmembrane transporter activity (Figure 2F). 5′UTR binding sites thus suggest that IFIT1 may post-transcriptionally regulate mRNAs encoding transcriptional regulators. In contrast, exclusively CDS-bound mRNAs were enriched for cytoskeletal processes and defense response to other organisms (Figure 2F). These region-specific enrichment patterns indicate that IFIT1 binding location on an mRNA may reflect distinct functional targeting of its transcript repertoire.

### Translational effects of IFIT1 loss do not localize to 5′UTR-bound cellular mRNAs

IFIT1 is a known translational regulator of vRNA, and the 5′UTR-enriched binding profile identified by PAR-dCLIP mirrors that of known cellular translational regulators (Lee et al. 2015; Zhang et al. 2026). We therefore asked whether IFIT1 loss affects the translation of its bound cellular RNAs using THP-1 cells carrying a validated *IFIT1* CRISPR deletion that renders IFIT1 protein near-undetectable by immunoblot (*IFIT1*_KO_, Supplemental Figures 2A, 3A and B).

To determine how the loss of IFIT1 affects ribosomal occupancy, we performed ribosome profiling on cGAMP-stimulated WT and *IFIT1*_KO_ THP-1s (two biological replicates each). Out of 10,230 detected mRNAs, 2,781 were translationally regulated, 609 of which demonstrated significant ribosome footprint (RPF) or translational efficiency (TE) changes that were independent of proportional RNA level changes (Uncoupled, Figure 3A) (Chothani et al. 2019). The remaining 2,172 translationally regulated mRNAs showed RPF changes that tracked proportionally with mRNA levels (designated “Coupled”, Figure 3A), indicating that for these mRNAs, translational effects cannot be distinguished from upstream changes in RNA abundance; they were therefore analyzed separately (Chothani et al. 2019).

**Figure 3.**
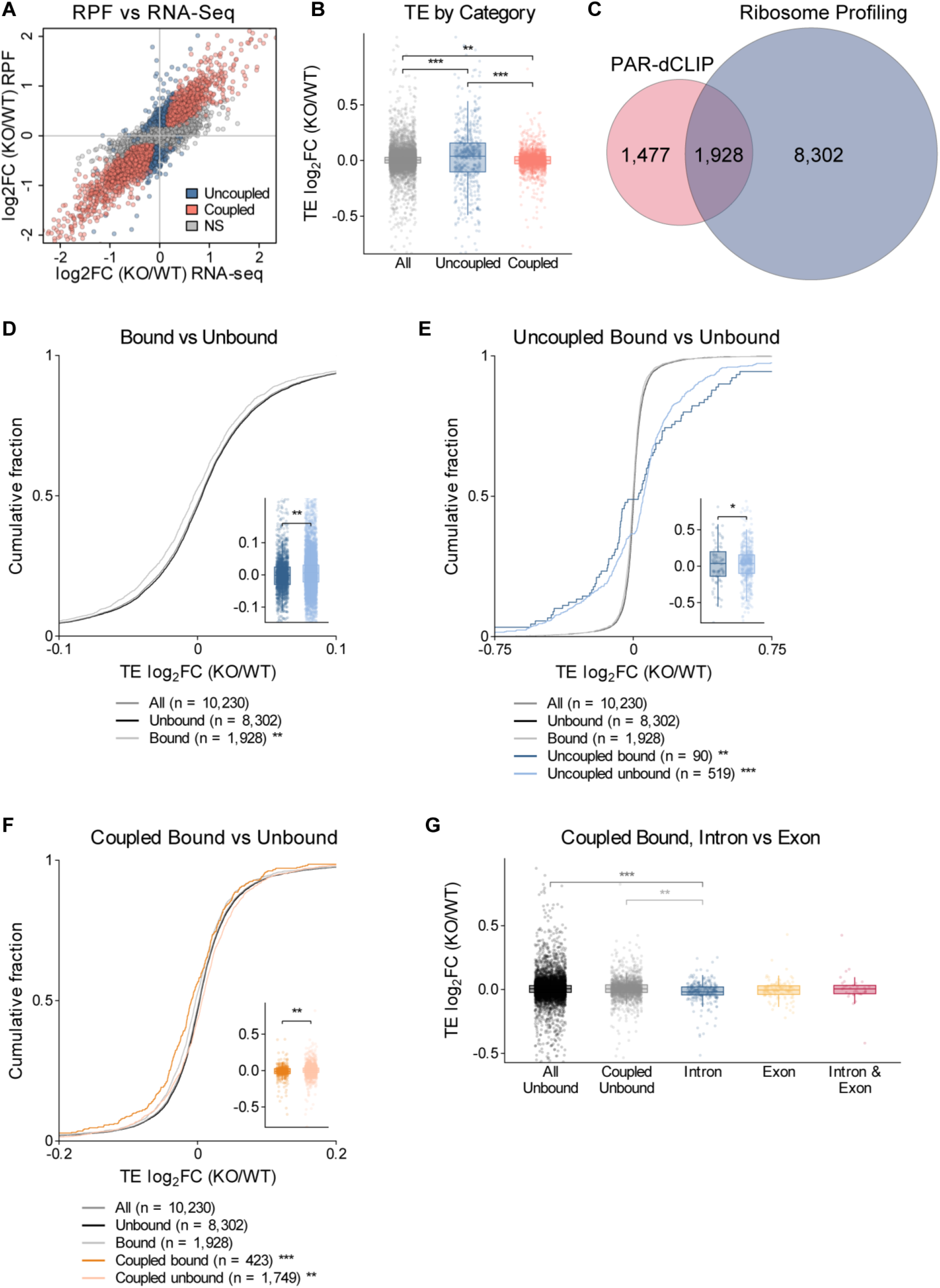
Translational effects of IFIT1 loss localize to intron-bound mRNAs rather than 5′UTR-bound mRNAs. Ribosome profiling of *IFIT1*_KO_ versus WT THP-1 cells after 16 h cGAMP stimulation (two biological replicates per genotype). Significance threshold: padj ≤ 0.05. Coupled, ribosome profiling footprint changes are proportional to RNA changes; Uncoupled, footprint or translational efficiency changes are independent of RNA changes. (A) Ribosome profiling footprint (RPF) log₂FC versus RNA log₂FC between *IFIT1*_KO_ and WT cells for all mRNAs (n = 10,230), colored by deltaTE category: Uncoupled (blue, n = 609), Coupled (salmon, n = 2,172) and not significant (gray, n = 7,449). (B) Translational efficiency (TE) log₂FC for all mRNAs (n = 10,230), Uncoupled mRNAs (n = 609) and Coupled mRNAs (n = 2,172). Uncoupled vs all: 0.038 vs 0.004, Wilcoxon p = 7.8 × 10⁻¹³; KS p = 1.6 × 10⁻⁶⁶; Fligner p = 4.6 × 10⁻²²⁴. Coupled vs all: 0.002 vs 0.004, Wilcoxon p = 0.45; KS p = 7.1 × 10⁻³; Fligner p = 7.7 × 10⁻⁵. Uncoupled vs Coupled: 0.038 vs 0.002, Wilcoxon p = 7.0 × 10⁻¹¹; KS p = 1.3 × 10⁻⁴⁹; Fligner p = 6.0 × 10⁻¹³⁸. (C) Overlap of PAR-dCLIP identified IFIT1-bound mRNAs (n = 3,405) with mRNAs detected by ribosome profiling (n = 10,230): 1,928 IFIT1-bound mRNAs were detected in ribosome profiling. (D) Cumulative distribution of TE log₂FC for all mRNAs (n = 10,230), IFIT1-bound mRNAs (n = 1,928) and unbound mRNAs (n = 8,302). Bound vs all unbound: −0.002 vs 0.006, Wilcoxon p = 2.8 × 10⁻⁷; KS p = 3.5 × 10⁻⁷; Fligner p = 0.36. Inset, box plots of bound and unbound mRNAs. (E) Cumulative distribution of TE log₂FC of Uncoupled bound (n = 90) and Uncoupled unbound mRNAs (n = 519), with all mRNAs (n = 10,230), all bound mRNAs (n = 1,928) and all unbound mRNAs (n = 8,302) for reference. Uncoupled bound vs all unbound: 0.038 vs 0.006, Wilcoxon p = 0.88; KS p = 2.1 × 10⁻¹⁰; Fligner p = 3.8 × 10⁻⁶⁷. Uncoupled bound vs category-matched unbound (inset box plot): 0.038 vs 0.038, Wilcoxon p = 0.58; KS p = 0.075; Fligner p = 0.016. Uncoupled unbound vs all unbound: 0.038 vs 0.006, Wilcoxon p = 6.6 × 10⁻¹⁴; KS p = 5.3 × 10⁻⁵⁸; Fligner p = 1.2 × 10⁻¹⁷³. (F) Cumulative distribution of TE log₂FC of Coupled bound (n = 423) and Coupled unbound mRNAs (n = 1,749), with all mRNAs (n = 10,230), all bound mRNAs (n = 1,928) and all unbound mRNAs (n = 8,302) for reference. Coupled bound vs all unbound: −0.012 vs 0.006, Wilcoxon p = 6.4 × 10⁻⁶; KS p = 3.4 × 10⁻⁷; Fligner p = 2.0 × 10⁻³. Coupled unbound vs all unbound: 0.005 vs 0.006, Wilcoxon p = 0.067; KS p = 2.1 × 10⁻³; Fligner p = 2.1 × 10⁻³. Coupled bound vs category-matched unbound (inset box plot): −0.012 vs 0.005, Wilcoxon p = 3.2 × 10⁻⁶; KS p = 4.9 × 10⁻⁷; Fligner p = 0.21. (G) TE of Coupled bound mRNAs by binding region: intron-bound (n = 270), exon-bound (n = 119) and those bound at both an intron and exon (n = 34), compared with all unbound (n = 8,302) and category-matched Coupled unbound mRNAs (n = 1,749). Coupled intron-bound vs all unbound: −0.019 vs 0.006, Wilcoxon p = 3.1 × 10⁻⁶; KS p = 2.5 × 10⁻⁶; Fligner p = 0.016. Coupled intron-bound vs category-matched unbound: −0.019 vs 0.005, Wilcoxon p = 1.9 × 10⁻⁶; KS p = 1.9 × 10⁻⁶; Fligner p = 0.32. Exon-bound and intron and exon-bound mRNAs did not differ from either reference; full statistics are in Supplemental Table 8. All p values are from two-sided Kolmogorov–Smirnov (KS), Wilcoxon rank-sum and Fligner–Killeen tests, Benjamini–Hochberg (BH)-adjusted across the three tests within each comparison. One, two or three asterisks indicate the number of tests passing BH-significance (p < 0.05). Box plots show the interquartile range with the line at the mean; whiskers extend to 1.5 × IQR. Inset box plots Y axis: TE log_2_FC. Full statistics are in Supplemental Table 8.

To compare these and subsequent populations, we used three complementary population tests: the Kolmogorov–Smirnov (KS) test for overall distribution, the Wilcoxon rank-sum test for shifts in central tendency, and the Fligner–Killeen test for differences in spread, each Benjamini–Hochberg (BH) corrected for multiple comparisons (Benjamini and Hochberg 1995). Full statistical comparisons are in Supplemental Table 8. Uncoupled mRNAs had a higher average TE than the total ribosome profiling population and also differed in the overall distribution and the spread of their TE values (mean 0.038 vs 0.004, Figure 3B). In contrast, Coupled mRNAs (n = 2,172) had a similar mean TE to the total population but differed in the overall distribution of their TE values, which were more closely clustered together (Figure 3B). Uncoupled and Coupled mRNAs significantly differed on all queried population-based metrics, distinguishing them as statistically distinct populations (mean 0.038 vs 0.002, Figure 3B). Having established distinct populations within the ribosome profiling dataset, we next queried the impact of IFIT1 binding status across the translationally regulated population at large, then within each defined population.

Of all the mRNAs identified in ribosome profiling, 1,928 of which overlapped as IFIT1-bound mRNAs identified in PAR-dCLIP (Figure 3C). IFIT1-bound mRNAs had a lower average TE than unbound mRNAs (n = 8,302) and differed in the overall distribution of their TE values (mean −0.002 vs 0.006, Figure 3D). Strikingly, only 90 of the 609 Uncoupled mRNAs were directly bound by IFIT1, indicating that the majority of independent translational effects observed upon IFIT1 loss occur on mRNAs that IFIT1 does not directly bind. These 90 Uncoupled bound mRNAs differed from all unbound mRNAs in the overall distribution and spread of their TE values but showed no significant shift in average TE (Figure 3E). Uncoupled bound mRNAs did not differ from their category-matched Uncoupled unbound mRNAs (n = 519) in average TE but did differ in population spread (Figure 3E). While Uncoupled bound mRNAs have subtle deviations in population spread from both unbound references, these cannot be statistically attributed to IFIT1 binding and are rather more likely due to the larger “Uncoupled” group membership as observed in Figure 3B.

Given IFIT1’s established role in regulating translation at the 5′UTR and our PAR-dCLIP data suggesting regional binding preferences, we assessed whether binding location was associated with the population-level spread observed in Figure 3E. No binding region subgroup differed from Uncoupled unbound mRNAs in average TE (Supplemental Figure 4A and B), and group sizes for CDS (n=5) and 3′UTR (n=6) were insufficient for meaningful statistical comparison. While 5′UTR-bound Uncoupled mRNAs (n=12) showed greater TE spread relative to all unbound mRNAs, they were indistinguishable from category-matched Uncoupled unbound mRNAs on all metrics (Supplemental Figure 4B). Intron-bound Uncoupled mRNAs (n = 63) differed from all unbound mRNAs in both the distribution and spread of their TE values but were indistinguishable from category-matched Uncoupled unbound mRNAs on all metrics (Supplemental Figure 4A). Together, these data indicate that the TE spread characteristic of Uncoupled bound mRNAs is not attributable to 5′UTR binding or to any single binding region.

Since Uncoupled bound mRNAs did not shift the mean relative to unbound mRNAs, we next asked whether the mean TE shift observed across all IFIT1-bound mRNAs (Figure 3D) was instead disproportionately driven by Coupled mRNAs. Indeed, Coupled bound mRNAs (n = 423) showed a significantly lower average TE than all unbound mRNAs and differed in both the overall distribution and spread of their TE values (mean −0.012 vs 0.006, Figure 3F). Coupled unbound mRNAs (n = 1,749), by contrast, showed no shift in average TE compared to all unbound mRNAs, but did differ in distribution and spread (Figure 3F). Coupled bound mRNAs had a significantly lower average TE than category-matched Coupled unbound mRNAs and also differed in overall distribution (mean −0.012 vs 0.005, Figure 3F), indicating that IFIT1 binding is associated with a distinct sub-population of the Coupled category with a lower average TE than all unbound mRNAs. This decrease in TE signal of Coupled bound mRNAs was driven by intron-bound mRNAs (n = 270), which had a lower mean TE than all unbound mRNAs (mean −0.019 vs 0.006) and category-matched Coupled unbound mRNAs (mean −0.019 vs 0.005, Figure 3G). Coupled mRNAs bound to exonic mRNA regions exhibited no significant TE changes relative to either reference group (Supplemental Figure 4C). The translational consequences of IFIT1 loss therefore localize to intron-bound mRNAs rather than to 5′UTR-bound mRNAs, and are strongest among Coupled bound mRNAs, whose translational changes track with changes in RNA abundance. We next turned to RNA abundance directly, asking whether IFIT1 binding is associated with changes in transcript levels.

### Reduced RNA abundance among IFIT1-bound mRNAs is concentrated in intron-bound Coupled mRNAs

Having found that the TE shift among IFIT1-bound mRNAs is concentrated in Coupled mRNAs, we next characterized the broader transcript-level changes in *IFIT1*_KO_ vs WT THP-1 cells. Of 4,223 mRNAs with significant RNA abundance changes between the cell types, 2,225 were classified as translationally regulated via ribosome profiling analysis (2,172 Coupled and 53 Uncoupled), and the remaining 1,998 changed in RNA abundance only (RNA-only, Figure 4A). The Coupled population showed broad downregulation of RNA abundance relative to the total significant population, differing not only in mean, but also in the heterogeneity of individual transcript responses (mean −0.195 vs −0.097, Figure 4B). RNA-only mRNAs (n = 1,998), in contrast, formed a distinct population with a significantly higher mean RNA log₂FC than both the general population (mean 0.014 vs −0.097) and the Coupled population (mean 0.014 vs −0.195, Figure 4B). Uncoupled mRNAs (n = 53) differed from the total significant population only in spread (Figure 4B). Because Coupled mRNAs were identified as the population with the greatest translational impact, and only 9 out of the 53 Uncoupled mRNAs are bound by IFIT1 (too few for meaningful statistics and subdivision by binding region), we excluded Uncoupled mRNAs from subsequent RNA analyses. We next examined the PAR-dCLIP-bound mRNAs with RNA abundance changes to determine whether direct IFIT1–RNA binding is associated with these changes, both as a whole and as partitioned by the translational response.

**Figure 4.**
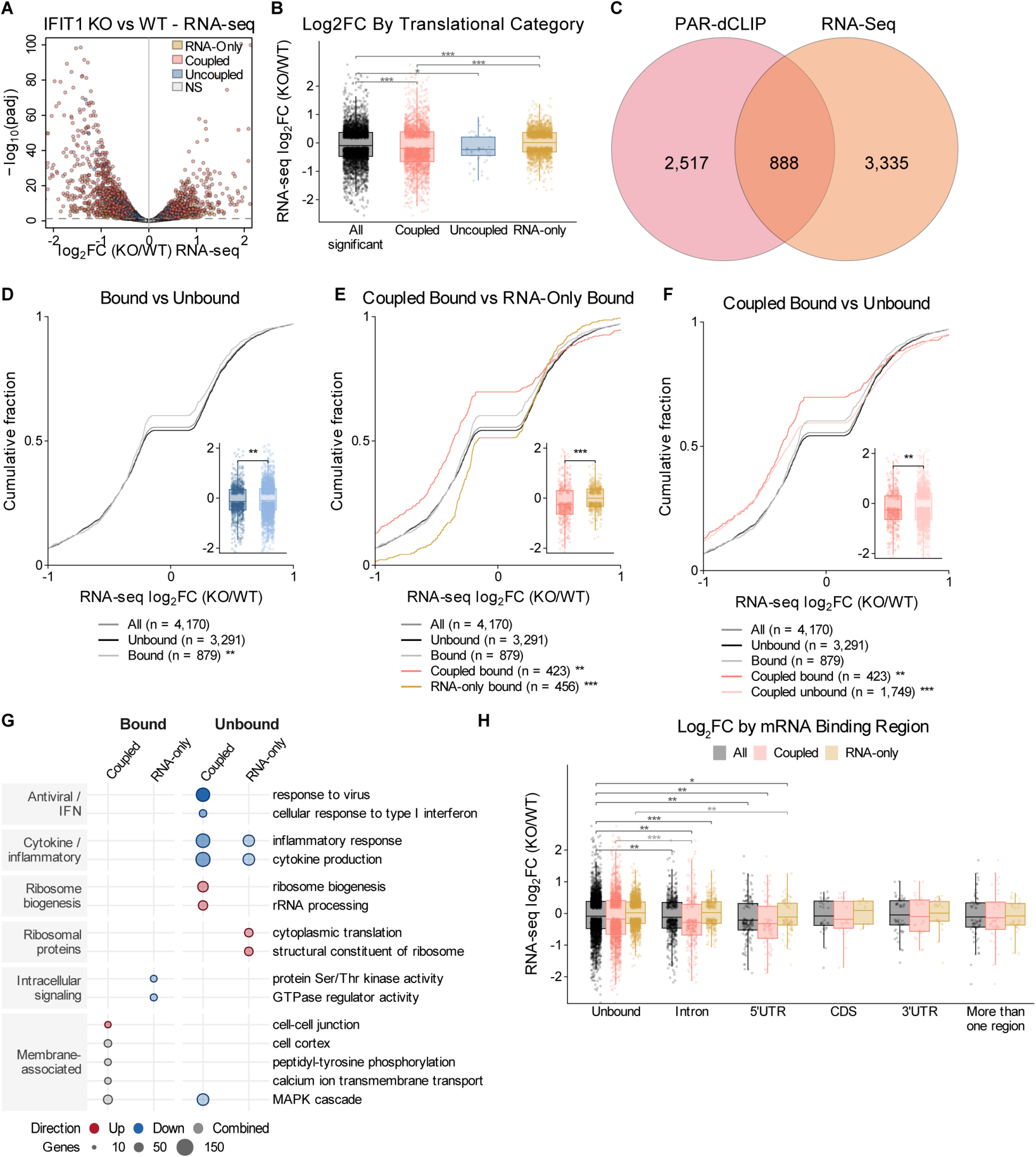
IFIT1 loss broadly remodels the transcriptome; intronic binding marks mRNAs with disproportionate RNA downregulation. RNA-seq of *IFIT1*_KO_ versus WT THP-1 cells after 16 h cGAMP stimulation (two biological replicates per genotype). Significance threshold: padj ≤ 0.05. Coupled, ribosome profiling footprint changes are proportional to RNA changes; Uncoupled, footprint or translational efficiency changes are independent of RNA changes; RNA-only, significant RNA change with no detected translational regulation. (A) Volcano plot of RNA log₂FC for all mRNAs (n = 10,230): those with only RNA changes (RNA-only, n = 1,998), Coupled mRNAs (n = 2,172), Uncoupled mRNAs (n = 53), and not significant (NS, n = 6,007). (B) RNA log₂FC for all significant mRNAs (n = 4,223), Coupled mRNAs (n = 2,172), Uncoupled mRNAs (n = 53) and RNA-only mRNAs (n = 1,998). Coupled vs all: −0.195 vs −0.097, Wilcoxon p = 1.5 × 10⁻¹⁰; KS p = 1.3 × 10⁻²⁰; Fligner p = 6.5 × 10⁻¹⁷. Uncoupled vs all: −0.231 vs −0.097, Wilcoxon p = 0.20; KS p = 0.10; Fligner p = 0.041. RNA-only vs all: 0.014 vs −0.097, Wilcoxon p = 3.9 × 10⁻¹²; KS p = 3.0 × 10⁻²³; Fligner p = 1.7 × 10⁻³³. Coupled vs RNA-only: −0.195 vs 0.014, Wilcoxon p = 1.5 × 10⁻³⁰; KS p = 4.0 × 10⁻⁶⁵; Fligner p = 1.8 × 10⁻⁵⁸. (C) Overlap of PAR-dCLIP identified IFIT1-bound mRNAs (n = 3,405) with significant mRNAs (n = 4,223): 888 IFIT1-bound mRNAs have RNA abundance changes upon IFIT1 loss (879 after excluding 9 Uncoupled bound mRNAs). (D) Cumulative distribution of RNA log₂FC for all significant mRNAs (n = 4,170), bound mRNAs (n = 879) and unbound mRNAs (n = 3,291). Bound vs all unbound: −0.129 vs −0.086, Wilcoxon p = 0.079; KS p = 4.0 × 10⁻³; Fligner p = 0.015. Uncoupled mRNAs (n = 53) are excluded from this and all subsequent panels. Inset, box plots of bound and unbound mRNAs. (E) Cumulative distribution of RNA log₂FC for Coupled bound mRNAs (n = 423) and RNA-only bound mRNAs (n = 456), with all unbound mRNAs (n = 3,291) for reference. Coupled bound vs all unbound: −0.263 vs −0.086, Wilcoxon p = 2.5 × 10⁻⁸; KS p = 3.7 × 10⁻¹⁰; Fligner p = 0.12. RNA-only bound vs all unbound: −0.005 vs −0.086, Wilcoxon p = 4.6 × 10⁻³; KS p = 1.9 × 10⁻⁸; Fligner p = 6.1 × 10⁻¹¹. Coupled bound vs RNA-only bound (inset box plot): −0.263 vs −0.005, Wilcoxon p = 7.9 × 10⁻¹³; KS p = 4.3 × 10⁻²⁰; Fligner p = 1.4 × 10⁻⁷. (F) Cumulative distribution of RNA log₂FC for Coupled bound mRNAs (n = 423) with all unbound mRNAs (n = 3,291), and category-matched Coupled unbound mRNAs (n = 1,749). Coupled bound vs all unbound: −0.263 vs −0.086, Wilcoxon p = 2.5 × 10⁻⁸; KS p = 3.7 × 10⁻¹⁰; Fligner p = 0.12. Coupled unbound vs all unbound: −0.179 vs −0.086, Wilcoxon p = 2.3 × 10⁻⁷; KS p = 5.3 × 10⁻¹⁵; Fligner p = 3.0 × 10⁻¹⁴. Coupled bound vs category-matched unbound: −0.263 vs −0.179, Wilcoxon p = 0.054; KS p = 1.8 × 10⁻³; Fligner p = 0.043. (G) Gene ontology of mRNAs with differential abundance grouped by binding status (bound, unbound) and translational category (Coupled, RNA-only), tested against all detected mRNAs. Unbound mRNAs show downregulated antiviral, interferon and inflammatory programs and upregulated ribosomal programs, neither enriched among bound mRNAs. Coupled bound mRNAs are enriched for membrane-associated terms; RNA-only bound mRNAs for protein serine/threonine kinase and GTPase regulator activity. Color, direction of RNA change (blue down, red up, gray combined); dot size, number of genes; darker shading, lower p_adj_. All significant terms are in Supplemental Table 7. (H) RNA log₂FC by IFIT1 binding region within all significant mRNAs, Coupled mRNAs and RNA-only mRNAs, compared with all unbound mRNAs (n = 3,291) and category-matched unbound mRNAs of the same set. Intron-bound vs all unbound: −0.120 vs −0.086, Wilcoxon p = 0.23; KS p = 0.016; Fligner p = 0.016. Coupled intron-bound vs all unbound: −0.286 vs −0.086, Wilcoxon p = 2.4 × 10⁻⁷; KS p = 2.3 × 10⁻⁸; Fligner p = 0.38. Coupled intron-bound vs category-matched unbound: −0.286 vs −0.179, Wilcoxon p = 0.035; KS p = 3.4 × 10⁻³; Fligner p = 0.035. RNA-only intron-bound vs all unbound: 0.026 vs −0.086, Wilcoxon p = 1.5 × 10⁻³; KS p = 1.5 × 10⁻⁷; Fligner p = 4.1 × 10⁻¹⁰. RNA-only intron-bound vs category-matched unbound: 0.026 vs 0.020, Wilcoxon p = 0.87; KS p = 0.71; Fligner p = 0.71. 5′UTR-bound vs all unbound: −0.214 vs −0.086, Wilcoxon p = 0.032; KS p = 0.016; Fligner p = 0.39. Coupled 5′UTR-bound vs all unbound: −0.320 vs −0.086, Wilcoxon p = 3.1 × 10⁻³; KS p = 1.2 × 10⁻³; Fligner p = 0.23. Coupled 5′UTR-bound vs category-matched unbound: −0.320 vs −0.179, Wilcoxon p = 0.20; KS p = 0.20; Fligner p = 0.59. RNA-only 5′UTR-bound vs all unbound: −0.117 vs −0.086, Wilcoxon p = 0.77; KS p = 0.52; Fligner p = 0.013. RNA-only 5′UTR-bound vs category-matched unbound: −0.117 vs 0.020, Wilcoxon p = 0.049; KS p = 0.049; Fligner p = 0.90. All significant: intron 579; 5′UTR 147; CDS 32; 3′UTR 53; more than one region 68. Coupled: unbound n = 1,749; intron 270; 5′UTR 70; CDS 20; 3′UTR 27; more than one region 36. RNA-only: unbound n = 1,542; intron 309; 5′UTR 77; CDS 12; 3′UTR 26; more than one region 32. CDS-, 3′UTR- and more-than-one-region-bound mRNAs did not differ from either reference; full statistics are in Supplemental Table 8. All p values are from two-sided Kolmogorov–Smirnov (KS), Wilcoxon rank-sum and Fligner–Killeen tests, Benjamini–Hochberg (BH)-adjusted across the three tests within each comparison. One, two or three asterisks indicate the number of tests passing BH-significance (p < 0.05). Box plots show the interquartile range with the line at the mean; whiskers extend to 1.5 × IQR. Inset box plots Y axis: RNA abundance log_2_FC. Full statistics are in Supplemental Table 8.

888 IFIT1-bound mRNAs identified via PAR-dCLIP had RNA abundance changes upon loss of IFIT1 (Figure 4C), of which 879 remained after excluding the 9 Uncoupled bound mRNAs. IFIT1 binding was associated with altered distribution and spread of RNA abundance relative to all unbound mRNAs (n = 3,291), indicating that bound mRNAs respond heterogeneously to IFIT1 loss rather than shifting uniformly, and that binding alone is insufficient to predict the direction of this response (Figure 4D). We then subdivided the IFIT1-bound population by Coupled bound mRNAs (n = 423) and RNA-only bound mRNAs (n = 456). Coupled and RNA-only bound mRNAs are highly distinct populations, differing in mean, distribution, and spread (mean −0.263 vs −0.005, Figure 4E), consistent with the two categories representing distinct modes of RNA regulation upon IFIT1 loss. While Coupled bound mRNAs showed a significant leftward shift in mean RNA log_2_FC relative to all unbound mRNAs (mean −0.263 vs −0.086, Figure 4F), category matched Coupled unbound mRNAs (n = 1,749) were similarly shifted (mean −0.179 vs −0.086, Figure 4F), indicating broad RNA downregulation as a property of the Coupled category as a whole. However, within this shared baseline, Coupled bound mRNAs remained distinguishable from Coupled unbound mRNAs in distribution and spread (Figure 4F), indicating that IFIT1-bound mRNAs are distinguishable from the category-wide shift. RNA-only bound mRNAs had a higher mean RNA log₂FC than all unbound mRNAs (mean −0.005 vs −0.086, Figure 4E) but were indistinguishable from category-matched RNA-only unbound mRNAs (n = 1,542) on all metrics (Supplemental Figure 5A), indicating that the association between IFIT1 binding and RNA abundance is confined to the Coupled population.

Gene ontology enrichment analysis showed that inflammatory mRNAs, including the IFIT1 paralogs IFIT2, IFIT3, and IFIT5, were downregulated upon IFIT1 loss, while ribosome-associated mRNAs were upregulated (Figure 4G, Supplemental Table 7). Both programs were restricted to unbound mRNAs and were not enriched among IFIT1-bound mRNAs. In contrast, IFIT1-bound mRNAs were enriched for signal transduction and cellular structural organization rather than inflammatory or ribosomal programs, with RNA-only bound mRNAs enriched for kinase and GTPase regulator activity and Coupled bound mRNAs for membrane-associated processes, including cell junctions, peptidyl-tyrosine phosphorylation and calcium ion transmembrane transport (Figure 4G). Together, these patterns separate the inflammatory and ribosomal programs carried by unbound mRNAs from the signaling components encoded by IFIT1-bound mRNAs.

To triangulate the factors responsible for the subtle difference between bound and unbound mRNAs in the Coupled category, we next assessed whether binding region is associated with differences in RNA abundance. Among Coupled mRNAs, intron-bound mRNAs (n = 270) showed the most robust RNA downregulation of any group, differing from all unbound mRNAs in mean and distribution (mean −0.286 vs −0.086, Figure 4H), a difference also observed against matched-category Coupled unbound mRNAs on every metric (mean −0.286 vs −0.179, Figure 4H). While intron-bound mRNAs with only an RNA change (n = 309) deviated from all unbound mRNAs on all metrics (mean 0.026 vs −0.086, Figure 4H), they did not differ from the matched-category comparison (Figure 4H), reflecting the category-wide observation in Supplemental Figure 5A rather than an effect of IFIT1 binding. IFIT1 binding upon introns thus has the most prominent effect on RNA abundance when the mRNAs have a translational outcome that is proportional to the decrease in RNA.

IFIT1 binding at the 5′UTR (n = 147) is associated with lower mean RNA abundance than all unbound mRNAs (mean −0.214 vs −0.086, Figure 4H). Within this group, RNA-only 5′UTR-bound mRNAs (n = 77) differed from all unbound mRNAs only in spread, yet had a lower mean RNA abundance than category-matched RNA-only unbound mRNAs (mean −0.117 vs 0.020, Figure 4H). While RNA-only mRNAs as a class had higher RNA abundance than the total population, 5′UTR binding returned it to the unbound level. 5′UTR-bound Coupled mRNAs (n = 70) were left shifted relative to all unbound mRNAs (mean −0.320 vs −0.086, Figure 4H), though they were indistinguishable from category-matched Coupled unbound mRNAs (Figure 4H), placing this shift with the Coupled category rather than with 5′UTR binding. Together these suggest that 5′UTR binding is associated with RNA abundance rather than with translation. Coding region-, 3′UTR-, and more than one region-bound mRNAs showed no difference in RNA abundance from either all unbound or matched-category unbound mRNAs (Figure 4H). IFIT1 binding region therefore distinguishes which mRNAs show reduced RNA abundance: among Coupled mRNAs it is intron binding, the only group differing in mean from both matched-category and all unbound mRNAs. Among RNA-only mRNAs it is 5′UTR binding, which is associated with lower RNA abundance relative to matched-category unbound mRNAs without a detectable effect on translation.

### Intron-bound mRNAs lose intronic signal disproportionately upon IFIT1 loss

We were next interested in whether RNA abundance changes could be computationally inferred as altered transcription or altered mRNA stability. We therefore performed exon-intron split analysis (EISA), which compares changes in intronic reads (Δintron— tracks transcription or nuclear processing) with changes in exonic reads (Δexon— tracks steady-state mRNA). Their difference (Δexon − Δintron) can be used as a proxy to reflect mRNA stability (Gaidatzis et al. 2015). When comparing *IFIT1*_KO_ vs WT cells, IFIT1-bound mRNAs had a higher exon-intron ratio than unbound mRNAs (n = 2,490 vs 7,711; mean 0.079 vs 0.044, Figure 5A). Both intronic and exonic signal decreased in bound mRNAs, with the intronic decrease approximately twice the exonic (mean −0.175 vs −0.102 and −0.096 vs −0.058, Supplemental Figure 6A). Within the EISA framework, this pattern is more consistent with a change in the unspliced transcript pool than with altered decay of mature mRNA. The ratio shift was carried by mRNAs with intronic binding (n = 1,579; mean 0.075 vs 0.044) and by mRNAs bound in more than one mRNA region (n = 218; mean 0.122 vs 0.044), which differed from all unbound in all parameters tested (Figure 5B). In both groups, intronic and exonic signal decreased, and the intronic decrease was the larger of the two (intron-bound, mean −0.175 vs −0.102 and −0.101 vs −0.058; bound in more than one region, mean −0.218 vs −0.102 and −0.096 vs −0.058, Supplemental Figure 6A). No ratio shift was observed for mRNAs bound in the 5′UTR, CDS or 3′UTR alone, although 5′UTR-bound mRNAs differed from unbound mRNAs in spread (Figure 5B). Intron content and transcript length were not matched between bound and unbound groups. The disproportionate decrease in intronic signal across bound mRNAs was therefore associated with intronic IFIT1 binding rather than any single exonic region.

**Figure 5.**
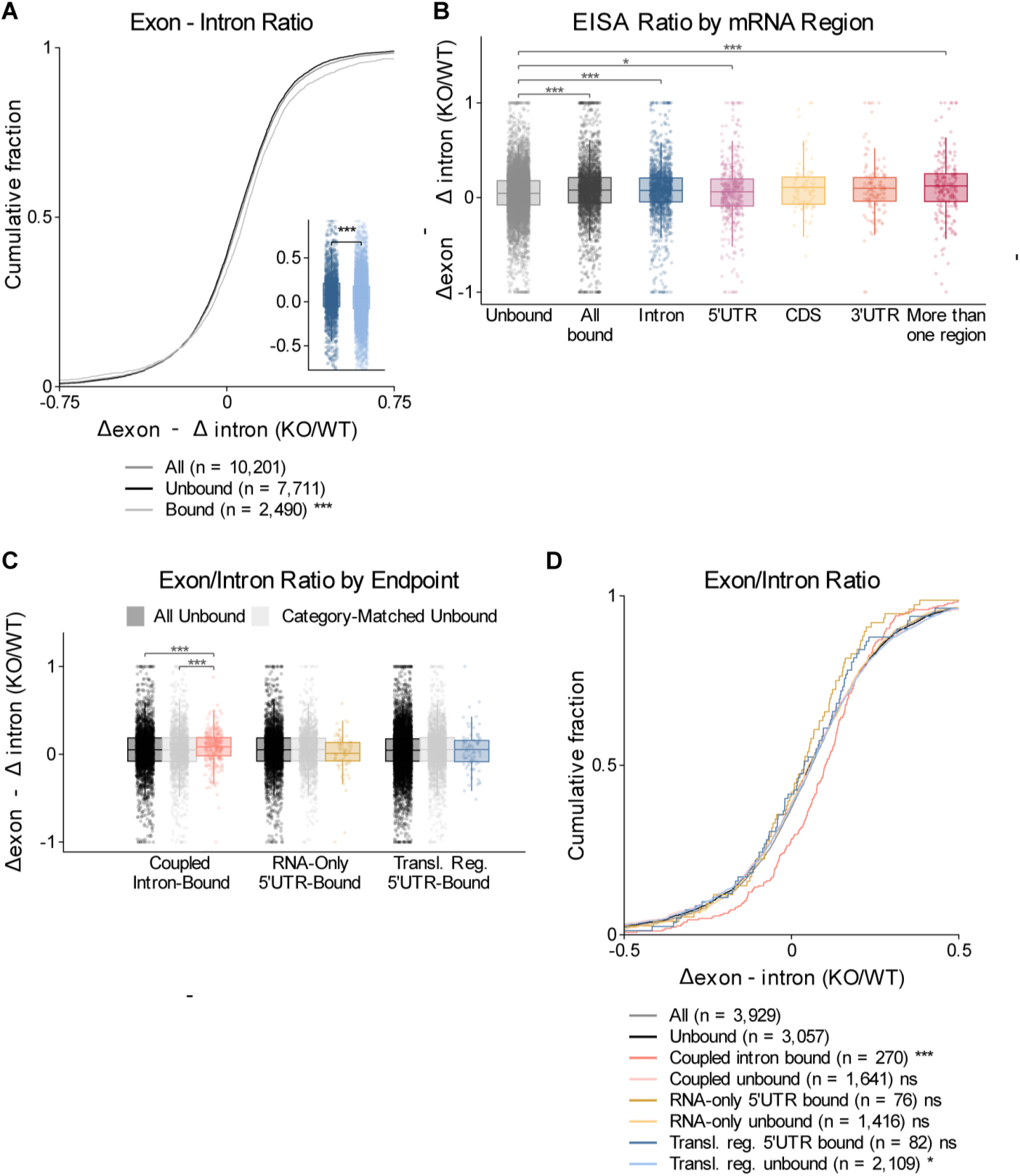
mRNAs bound at introns lose intronic signal upon IFIT1 loss. Exon-intron split analysis (EISA) of *IFIT1*_KO_ versus WT RNA-seq. Δintron (intronic reads, reflecting pre-mRNA) and Δexon (exonic reads, mainly reflecting mature mRNA) are log₂FC, KO versus WT. Δexon − Δintron is the change in the exon-intron ratio. (A) Cumulative distribution of Δexon − Δintron for all mRNAs with EISA values (n = 10,201), unbound mRNAs (n = 7,711) and all IFIT1-bound mRNAs (n = 2,490). Bound vs all unbound: 0.079 vs 0.044, Wilcoxon p = 3.4 × 10⁻⁸; KS p = 2.8 × 10⁻⁸; Fligner p = 4.8 × 10⁻⁷. Inset, box plots of bound and unbound mRNAs, Y axis: Δexon − Δintron log_2_FC. (B) Δexon − Δintron by IFIT1 binding region: unbound (n = 7,711), all bound (n = 2,488), intron (n = 1,579), 5′UTR (n = 461), CDS (n = 85), 3′UTR (n = 145) and more than one region (n = 218). Bound mRNAs without an assigned binding region (n = 2) are excluded. Each box is compared with unbound mRNAs. All bound mRNAs vs all unbound: 0.079 vs 0.044, Wilcoxon p = 2.8 × 10⁻⁸; KS p = 2.2 × 10⁻⁸; Fligner p = 4.9 × 10⁻⁷. Intron-bound vs all unbound: 0.075 vs 0.044, Wilcoxon p = 3.8 × 10⁻⁷; KS p = 6.8 × 10⁻⁸; Fligner p = 0.021. 5′UTR-bound vs all unbound: 0.061 vs 0.044, Wilcoxon p = 0.43; KS p = 0.061; Fligner p = 5.1 × 10⁻⁷. Bound in more than one region vs all unbound: 0.122 vs 0.044, Wilcoxon p = 3.4 × 10⁻⁴; KS p = 4.6 × 10⁻⁴; Fligner p = 1.9 × 10⁻⁴. CDS- and 3′UTR-bound mRNAs did not differ from the reference; full statistics are in Supplemental Table 8. (C) Δexon − Δintron for three bound groups, two identified as significant by the ribosome profiling and RNA abundance analyses and one predicted by the current IFIT1 model, each shown with the all unbound reference of its own analysis set (black) and its category-matched unbound reference (light gray); Coupled intron-bound (n = 270; matched n = 1,641), RNA-only 5′UTR-bound (n = 76; matched n = 1,416) and translationally regulated 5′UTR-bound mRNAs (n = 82; matched n = 2,109). Coupled intron-bound and RNA-only 5′UTR-bound mRNAs share the same all unbound reference, taken from mRNAs with significant RNA abundance changes (n = 3,057). Translationally regulated 5′UTR-bound mRNAs are referenced to the unbound mRNAs of the translational-efficiency-tested set (n = 7,642). Coupled intron-bound vs all unbound: 0.085 vs 0.052, Wilcoxon p = 2.4 × 10⁻³; KS p = 2.7 × 10⁻⁴; Fligner p = 9.5 × 10⁻⁵. Coupled intron-bound vs category-matched unbound: 0.085 vs 0.049, Wilcoxon p = 3.1 × 10⁻³; KS p = 7.0 × 10⁻⁴; Fligner p = 4.0 × 10⁻⁵. RNA-only 5′UTR-bound vs all unbound: 0.010 vs 0.052, Wilcoxon p = 0.31; KS p = 0.31; Fligner p = 0.29. RNA-only 5′UTR-bound vs category-matched unbound: 0.010 vs 0.054, Wilcoxon p = 0.29; KS p = 0.29; Fligner p = 0.29. Translationally regulated 5′UTR-bound vs all unbound: 0.055 vs 0.046, Wilcoxon p = 0.99; KS p = 0.99; Fligner p = 0.99. Translationally regulated 5′UTR-bound vs category-matched unbound: 0.055 vs 0.054, Wilcoxon p = 0.74; KS p = 0.74; Fligner p = 0.74. Translationally regulated unbound vs all unbound: 0.054 vs 0.046, Wilcoxon p = 0.17; KS p = 0.17; Fligner p = 0.013. (D) Cumulative distribution of Δexon − Δintron for the groups in (C), with all mRNAs with significant RNA abundance changes (n = 3,929) and their unbound mRNAs (n = 3,057) shown for reference. Significance is relative to all unbound reference of each group’s own analysis set. Statistics as in (C). All p values are from two-sided Kolmogorov–Smirnov (KS), Wilcoxon rank-sum and Fligner–Killeen tests, Benjamini–Hochberg (BH)-adjusted across the three tests within each comparison. One, two or three asterisks indicate the number of tests passing BH-significance (p < 0.05). Box plots show the interquartile range with the line at the mean; whiskers extend to 1.5 × IQR. Full statistics are in Supplemental Table 8.

We next asked how the EISA metrics specifically changed in the significant categories identified by the ribosome profiling and RNA abundance analyses: Coupled intron-bound mRNAs and RNA-only 5′UTR-bound mRNAs. We also assessed the group associated with the original hypothesis and current IFIT1 model, translationally regulated 5′UTR-bound. Of the three groups, only Coupled intron-bound mRNAs shifted the exon-intron ratio (Figure 5C and 5D). Their ratio rose relative to both all unbound mRNAs (n = 270, mean 0.085 vs 0.052, Figure 5C and 5D) and category-matched unbound mRNAs (mean 0.085 vs 0.049, Figure 5C). Both intronic and exonic signal decreased, with the intronic decrease the larger of the two, suggesting the ratiometric change was driven by a disproportionate loss in intronic signal (mean −0.418 vs −0.169 and −0.333 vs −0.118, Supplemental Figure 6B–E). Neither 5′UTR-bound group could be distinguished in exon-intron ratios from either reference by any test (Figure 5C and 5D). Because the ratio reports only the difference between the two components, we examined each separately. Despite a spread difference, RNA-only 5′UTR-bound mRNAs (n = 76) showed no change in mean intronic or exonic signal against either reference (Supplemental Figure 6B–E). Thus, the reduced RNA abundance of RNA-only 5′UTR-bound mRNAs observed in Figure 4H is unresolved by EISA. Translationally regulated 5′UTR-bound mRNAs (n = 82) decreased in both intronic and exonic signal relative to all unbound mRNAs (mean −0.374 vs −0.088 and −0.319 vs −0.042, Supplemental Figure 6B–E), but could not be distinguished from their category-matched unbound set in either component (Supplemental Figure 6B–E), suggesting that the decrease in each signal is not due to IFIT1 binding. Together, these results show that the RNA abundance decreases described above are accompanied by a disproportionate loss of intronic signal only where IFIT1 binds introns. Coupled intron-bound mRNAs, identified as a significant subset in both ribosome profiling and RNA abundance changes, had the greatest mean exon-intron ratio of any intron-bound subcategory (Supplemental Table 8). In contrast, no 5′UTR-bound group shifted the exon-intron ratio in mean relative to either reference.

## Discussion

We identify IFIT1 as an RNA-binding protein that binds cellular mRNA predominantly within introns and secondarily at the 5′UTR. The consequences of IFIT1 loss depend on where a transcript is bound. Coupled mRNAs, in which translational and RNA changes move together, showed reduced RNA abundance and ribosome occupancy when bound at introns. Intron-bound Coupled mRNAs are also associated with a disproportionate loss of intronic relative to exonic signal, suggesting that these changes originate in the unspliced transcript pool. RNA-only mRNAs, which change at the RNA level without a measured translational effect, showed reduced RNA abundance relative to their unbound counterparts when bound at the 5′UTR. 5′UTR-bound RNA-only mRNAs showed no shift in the balance of intronic and exonic signal, indicating that these abundance changes cannot be computationally pinpointed to pre- or mature mRNA.

The prevailing model of IFIT1 is of a cap-binding translational repressor of vRNA lacking 2′-O-methylation (Pichlmair et al. 2011; Habjan et al. 2013; Abbas et al. 2017). While we found that IFIT1 binding upon cellular mRNAs was enriched in the 5′UTR, the translational consequences did not follow the model established with vRNA. mRNAs that were both translationally regulated and 5′UTR-bound, the group this model predicts should be most affected, could not be distinguished from the matched-category unbound population. Cellular mRNAs carry cap1 structures that IFIT1 binds poorly (Pichlmair et al. 2011; Habjan et al. 2013; Kumar et al. 2014; Hyde and Diamond 2015; Abbas et al. 2017), so 5′UTR binding on cellular RNA alone may not reflect cap engagement. The IFIT2-IFIT3 heterodimer provides a precedent for a second recognition mode, binding near the start codon according to 5′UTR length rather than cap chemistry (Glasner et al. 2025). Intronic binding made up the dominant mRNA binding region, which is unexpected for a protein described as predominantly cytoplasmic. A nuclear pool of IFIT1 has been reported in differentiated THP-1 cells (John et al. 2018), and both the intronic binding sites identified in PAR-dCLIP and loss of bound intronic signal between the KO and WT identified by EISA may reflect engagement with pre-mRNA. The disproportionate loss of intronic signal is inferred from steady-state measurements, so it does not identify the step that produces it, which intron retention or isoform-specific binding could also generate. Nascent transcription and metabolic labeling approaches that resolve synthesis, processing and decay separately would distinguish these possibilities: TT-seq recovers full-length transient transcripts and estimates both synthesis and degradation rates (Schwalb et al. 2016), PRO-seq maps transcriptionally engaged polymerase at base-pair resolution (Mahat et al. 2016), and SLAM-seq reports stability of the mature, polyadenylated pool (Herzog et al. 2017).

Gene ontology of IFIT1-bound mRNAs partitioned by both binding site and functional outcome. mRNAs bound at the 5′UTR enriched for transcriptional regulators. IFIT1-bound Coupled mRNAs, most of which are intron-bound, enriched for membrane-associated components including cell junction and calcium transport. IFIT1-bound mRNAs that were only associated with RNA abundance changes enriched for cytoplasmic kinases and GTPase regulators. The expression changes that followed IFIT1 loss, by contrast, fell mostly on mRNAs IFIT1 does not bind, including the interferon and inflammatory programs. One possibility is that post-transcriptional effects on bound transcriptional regulators propagate to their downstream targets, which would place much of the response to IFIT1 loss one step removed from binding. We have not tested whether the bound transcription factors mediate these changes, or whether the signaling enrichments have functional consequences.

*IFIT2, IFIT3* and *IFIT5* are also depleted in *IFIT1*_KO_ cells, so some effects could reflect loss of IFIT2–IFIT3 activity rather than loss of IFIT1. One observation argues against this for the translational effects: loss of IFIT2–IFIT3, which represses short-5′UTR mRNAs (Glasner et al. 2025), would be expected to raise their translational efficiency, whereas the shift we observe among IFIT1-bound mRNAs is downward. The intronic signature is harder to attribute, since no nuclear or pre-mRNA function has been described for IFIT2, IFIT3 or IFIT5, though we cannot exclude an indirect contribution. That the exon-intron shift is present in mRNAs with intronic IFIT1 binding sites and absent from mRNAs bound in the 5′UTR, CDS or 3′UTR alone, argues for a binding-dependent effect.

Together, these data establish IFIT1 as a cellular RNA-binding protein with a binding profile and functional signature distinct from those described on vRNA. This report provides the first transcriptome-wide map of IFIT1 occupancy on cellular mRNAs. The association between intronic binding and disproportionate loss of intronic signal indicates that the effect of IFIT1 binding is most apparent on unspliced mRNAs. These findings define a contrasting starting point for determining how IFIT1 engages the cellular transcriptome beyond its established role in viral restriction.

## Materials and Methods

### Cell Culture and Treatments

Human THP-1 monocytes (ATCC) were cultured in RPMI (Gibco) supplemented with 10% heat-inactivated fetal bovine serum (FBS, Peak Serum), 1% penicillin and streptomycin (Gibco), 1% L-glutamine (Gibco), and 1% sodium pyruvate (Gibco). HEK293 and HEK293T cells (ATCC) were cultured in DMEM (Gibco) supplemented with 10% heat-inactivated FBS, 1% penicillin and streptomycin, and 1% L-glutamine. Cells carrying selection markers were maintained in 25 µg/mL blasticidin (Invivogen) and/or 100 µg/mL hygromycin (Invivogen). All cells were cultured at 37 °C and 5% CO₂. All relevant cell treatments occurred over 16 h: 5 µM phosphorothioate cyclic GMP-AMP (2′3′-cGAMP(PS)₂, (R,R); Vanderbilt Institute of Chemical Biology Molecular Design and Synthesis Center), 100 µM 4SU (same source), and 1 µg/mL doxycycline (Sigma-Aldrich).

### Generation of doxycycline-inducible FLAG-HA-IFIT1 cells

Generation of doxycycline-induced IFIT1 overexpression cell lines was performed as described (Kim et al. 2020; Rothamel et al. 2021). Briefly, the third-generation lentiviral transduction protocol (Campeau et al. 2009) used HEK293T cells to propagate lentivirus which was then used to produce THP-1 and HEK293 lines expressing the reverse tetracycline-controlled transactivator (rtTA). Lentiviral particles were size selected through centrifugation using a 100,000 MWCO filter (Millipore) in lieu of a sucrose cushion. THP-1-rtTA and HEK293-rtTA cells were then transduced with a vector containing the coding sequence of IFIT1 (RefSeq NM_001548.5) with a FLAG-HA tag (Spitzer et al. 2011). THP-1s were spinoculated with lentivirus for 2 h at 800 x *g*. rtTA lines were selected in hygromycin. FLAG-HA-IFIT1-expressing lines were selected in both hygromycin and blasticidin. Expression was verified by immunoblot against HA (Figure 1B and Supplemental Figure 2A).

### Generation and validation of *IFIT1* knockout cells

THP-1 *IFIT1* knockout cells were generated as described (Rothamel et al. 2021; Wardyn et al. 2021). A predesigned Alt-R CRISPR-Cas9 crRNA targeting IFIT1 (GGCTGCATATCGAAAGACAT; IDT) or a non-targeting control crRNA (IDT) was annealed to ATTO-488-labeled tracrRNA (IDT) and complexed with Alt-R SpCas9 Nuclease V3 (IDT). Ribonucleoprotein complexes were electroporated using the Neon Transfection System (Thermo Fisher; 1,600 V, 10 ms, 3 pulses). Two days later, ATTO-488-positive cells were sorted into conditioned medium at 10 cells per well on a five-laser BD FACSAria with a 100 µm nozzle. THP-1 cells do not tolerate single-cell sorting well, so the knockout populations are oligoclonal rather than clonal. Genomic editing was confirmed via PCR across the cut site (CGCCTGGATGGCTTTAAATTAG and CCCTATCTGGTGATGCAGTAAG; Phusion High-Fidelity DNA Polymerase, NEB) resolved on a 3% agarose gel (Supplemental Figure 3A). The gel-purified amplicon was sequenced via Sanger sequencing (GenHunter). The deletion junction was called from the chromatograms against the GRCh38 reference in both forward and reverse traces (Supplemental Figure 3B). Reads spanning the edit site were extracted from the RNA-seq alignments with GenomicAlignments (Lawrence et al. 2013) and classified as intact, in-frame or frameshifted (Supplemental Table 9). Approximately 90% of the population carries a single 123 bp in-frame deletion (chr10:89,402,914–89,403,036, GRCh38), with the remaining 10% unedited. Loss of IFIT1 protein was confirmed by immunoblot after 16 h cGAMP stimulation (Supplemental Figure 2A).

### Immunoblotting

5 µg of each sample was separated on 8% SDS-PAGE gels, semi-dry transferred (Trans-Blot, Bio-Rad) to 0.45 µm Immobilon-FL PVDF membrane (Millipore), processed by a standard immunoblot protocol, and detected by enhanced chemiluminescence (Luminata Forte ECL, Millipore) on a ChemiDoc MP imaging system (Bio-Rad). Primary antibodies: anti-IFIT1 (Proteintech 23247-1-AP, 1:1,000), anti-HA (BioLegend 901502, 1:1,000), anti-ELAVL1 (Abcam ab200342, 1:1,000), anti-TUBA4A (Abcam ab7291, 1:5,000) and HRP-conjugated anti-β-actin (Invitrogen MA5-15739-HRP, 1:10,000). Secondaries were HRP-conjugated goat anti-mouse (Jackson ImmunoResearch 115-035-166) and goat anti-rabbit (Jackson ImmunoResearch 111-035-144) IgG, both 1:10,000.

### CLASP

Crosslink-and-solid-phase purification of RNPs from HEK293 cells expressing FLAG-HA-IFIT1 was performed as described (Kim et al. 2020). Cells were treated with cGAMP, 4SU, and/or doxycycline, followed by UV crosslinking at 365 nm and purification under denaturing conditions. Samples were run on 8% gels and either silver stained or immunoblotted.

### PAR-dCLIP

PAR-dCLIP was performed on cGAMP-stimulated, doxycycline-induced FLAG-HA-IFIT1 THP-1 cells exactly as described (Lisy et al. 2024), in two biological replicates, with an anti-FLAG M2 antibody (Sigma) for immunoprecipitation. Libraries were sequenced on the Illumina NovaSeq X (1.5B flow cell, single-end 150 bp) at Vanderbilt Technologies for Advanced Genomics (VANTAGE) to a depth of 50 million reads per sample.

### PAR-dCLIP data processing

Reads were processed with PARpipe2, an updated version of PARpipe (Mukherjee et al. 2019), against the GRCh38 primary assembly with the GENCODE v45 primary assembly basic annotation. Three settings departed from the pipeline defaults: alignment allowed up to three mismatches rather than one, repetitive-element removal was disabled so that reads mapping to repetitive elements were retained, and PARalyzer was run with a bandwidth of 2. Binding sites were called with PARalyzer (Corcoran et al. 2011). The two biological replicates were concatenated at the FASTQ stage. T-to-C conversion specificity (ConvSpec) was computed per binding site as log₂ (T-to-C conversion events / non-T-to-C mismatches) and recomputed from summed counts when sites were collapsed per transcript. For protein-coding genes, the mRNA region of each cluster was assigned with the RNA Centric Annotation System (RCAS) (Uyar et al. 2017) across all annotated isoforms by a fixed category rank (CDS, then 3′UTR, then 5′UTR, then intron); consequently a cluster is called intronic only when it overlaps no exonic feature on any isoform. Binding sites with no mRNA region in the basic annotation were assigned the RCAS region from the GENCODE v47 comprehensive annotation when the overlapping feature had the same coordinates and belonged to the same gene. Bound mRNAs with no annotated region (n = 3) were excluded from region-specific analyses only. Read and binding-site counts at each step are given in Supplemental Table 1.

### RNA sequencing

WT, OE, and KO THP-1 cells were treated with cGAMP and/or doxycycline for 16 h or left untreated, in 2 biological replicates per condition. RNA was extracted using TRIzol (Invitrogen) according to manufacturer’s instructions. PolyA-selected or total RNA was sequenced on a NovaSeq X (paired-end 150 bp) at VANTAGE to a depth of 50 million reads per sample. Reads were trimmed using Trim Galore (Martin 2011), aligned with STAR aligner (Dobin et al. 2013), filtered to MAPQ ≥ 30 with SAMtools (Danecek et al. 2021), and counted with featureCounts (Liao et al. 2014). Differential expression was computed with DESeq2 (Love et al. 2014).

### Ribosome profiling and RNA sequencing

*IFIT1*_KO_ and WT THP-1 cells were stimulated with cGAMP for 16 h, in two biological replicates per genotype. Ribosome profiling was performed as described (McGlincy and Ingolia 2017; Roberson et al. 2026), taking monosome footprints only. Footprints were size-selected at 25–34 nt, depleted of rRNA with siTOOLs riboPOOLs (H. sapiens), and sequenced on an Illumina NovaSeq X (1.5B flow cell, single-end 100 bp) at VANTAGE to a depth of 100 million reads per sample. Input RNA was collected from the same lysate and sequenced as described under RNA sequencing using a total RNA library preparation.

### RNA-seq and ribosome profiling data processing

Footprints: Adapters were removed and libraries demultiplexed by barcode with cutadapt (Martin 2011). Reads mapping to non-coding RNA were removed with bowtie 1.3.1 (Langmead et al. 2009; Langmead 2010). Duplicate reads were collapsed, and the remaining unique molecular identifiers were trimmed with a second round of cutadapt. Preprocessed footprints were aligned with STAR, filtered to MAPQ ≥ 30, and assigned to genes with featureCounts, using settings specific to footprint reads.

Inputs: Input RNA libraries were processed as described under RNA sequencing.

Differential expression and translational efficiency were computed using the deltaTE method (Chothani et al. 2019), a DESeq2 interaction model comparing footprints over inputs between *IFIT1*_KO_ and WT samples. Transcripts were classified by deltaTE as Forwarded (proportional RNA and ribosome footprint changes), Exclusive, Intensified, Buffered, Buffered-Special, TE only, RNA only, RPF only, or not significant. Coupled mRNAs are those classed as Forwarded; Uncoupled mRNAs are those classed as Exclusive, Intensified, Buffered, Buffered-Special, TE only or RPF only. Significant changes were defined as DESeq2 padj ≤ 0.05.

### Exon-intron split analysis (EISA)

EISA (Gaidatzis et al. 2015) was performed with eisaR on the RNA-seq input libraries using GENCODE v45 basic annotation. For each protein-coding gene, the exonic region was the union of its exons across all isoforms; the intronic region was the gene body minus every annotated exon, extended 10 nt on each side. Read pairs in regions shared by overlapping protein-coding genes were discarded. Counting used featureCounts, with exons kept in the annotation so pairs spanning an exon-intron boundary were not counted as intronic. Only genes with non-zero exonic and intronic counts in every replicate were retained. Δexon and Δintron are log₂FCs (KO/WT) of exonic and intronic counts; Δexon − Δintron is the change in the exon-intron ratio.

### 5′UTR metagene

For each RCAS-annotated 5′UTR binding site on a protein-coding mRNA, the site midpoint was placed on the Ensembl canonical transcript of its gene as a percentage of the genomic distance from the transcription start site to the start codon, according to the RCAS 5′UTR definition (Uyar et al. 2017). Sites falling outside this span were excluded (533 of 1,094 sites retained). Kernel density (bandwidth 100/12 percentage points) was compared with a null generated by placing each site uniformly between 0 and 100%, repeated 5,000 times; the null is shown as its mean with a 2.5th–97.5th percentile band.

### Binding-site nucleotide composition

For T-C filtered mRNA binding sites, nucleotide fractions and GC content were computed from the site sequence. GC was calculated with and without U in the denominator, so that 4SU-dependent U enrichment at crosslinked sites cannot drive the result. For each gene, the mean value across its sites was compared with the same region of the same gene, with every PAR-dCLIP cluster masked. Backgrounds were the union of the gene’s GENCODE v45 basic transcripts, stranded, with regions matching the RCAS labels. Site and background were compared by paired Wilcoxon signed-rank test in six categories — all sites, exonic, intronic, 5′UTR, CDS and 3′UTR — Benjamini–Hochberg adjusted within each metric.

### Motif discovery

De novo motif discovery was performed with STREME (Bailey 2021) separately on mRNA, lncRNA, and repetitive-element binding sites, each against two backgrounds. The matched background drew same-length windows avoiding every binding site: for mRNA, the same region of a random protein-coding transcript; for lncRNA, a random lncRNA gene body; for repeats, another copy of the same RepeatMasker (http://www.repeatmasker.org) subfamily. The second background was a dinucleotide shuffle of the site sequences themselves. Motif width was limited to 4–12 nucleotides. Motifs significant in any run were trimmed to their high-information core and compared all-against-all with TomTom (Gupta et al. 2007). Motifs linked at q ≤ 0.05 were grouped into families, each represented by its most significant member. The family recovered in more than one run is shown in Supplemental Figure 2B, and all six runs are reported in Supplemental Table 6.

### Gene ontology

Three enrichment analyses were performed. PAR-dCLIP mRNAs, including subsets divided by mRNA region, were tested against all mRNAs expressed in the FLAG-HA-IFIT1 overexpression RNA-seq with length correction using goseq (Young et al. 2010). mRNA subregions were tested against T-C filtered PAR-dCLIP-bound mRNAs with clusterProfiler enrichGO (Yu et al. 2012). Transcripts with significant RNA abundance changes, including every subdivision based on binding and translational status, were tested against all detected transcripts with clusterProfiler enrichGO. Expression in the overexpression RNA-seq background reference was defined as a non-zero count in both biological replicates when counted against an annotation combining the exonic and intronic intervals of each gene in the GENCODE v47 comprehensive annotation; gene lengths for the length correction were taken from that same annotation. p values were Benjamini–Hochberg adjusted and significance defined as adjusted p ≤ 0.05. For Figure 2F, significant terms from the PAR-dCLIP goseq and enrichGO analyses were pooled within each region and grouped by shared genes (Jaccard index ≥ 0.2, average linkage), each group represented by its most significant term.

### Quantification and statistical analysis

Analyses were performed in R. Per-binding-site and per-gene measurements from PAR-dCLIP, ribosome profiling, RNA sequencing and EISA were combined into a single integrated table (Supplemental Table 10). Distributions of log₂FC of translational efficiency and RNA abundance, and of EISA metrics were compared with three two-sided tests: Kolmogorov–Smirnov for the overall distribution, Wilcoxon rank-sum for location (with Cliff’s δ as effect size) and Fligner–Killeen for spread. p values were Benjamini–Hochberg adjusted across the three tests within each comparison, and significance was defined as adjusted p ≤ 0.05; asterisks in the figures indicate the number of significant tests out of three. Each bound group was compared both with all unbound mRNAs of the same dataset and with unbound mRNAs of the same category. Differential expression used the DESeq2 Wald test with Benjamini–Hochberg adjustment and a threshold of padj ≤ 0.05. All values were included in the tests; plot axes are cropped for display only. Every comparison, with n, means, adjusted p values and Cliff’s δ, is given in Supplemental Table 8.

### Use of Artificial Intelligence

Claude Opus 5 (Anthropic) was used for scripting assistance and debugging, and assistance with manuscript editing. All analyses, results and interpretations are the authors’ own, and the authors verified all content.

### Data Deposition

Raw and processed sequencing data have been deposited in the NCBI Gene Expression Omnibus (GEO) under accessions GSE361067 (IFIT1 PAR-dCLIP), GSE361084 (RNA sequencing), and GSE361085 (ribosome profiling). All custom scripts used for data processing and statistical analyses will be made publicly available on GitHub (https://github.com/SamLisy/IFIT1_PARdCLIP_Ribosome-Profiling_RNA-Seq) upon publication.

## Acknowledgments

This work was supported by the NIH (NIGMS 5R35GM119569 M Ascano, and CBMSTP T32 2T32GM008554-21, S Lisy) and Vanderbilt Institute for Clinical and Translational Research Grant (VR72530, S Lisy). We thank Angela Jones at the Vanderbilt Technologies for Advanced Genomics (VANTAGE) core for sequencing each library, including assistance with designing custom adapters and accommodating small-RNA library runs. 2′3′-cGAMP(PS)₂ and 4SU were provided by the Vanderbilt Institute of Chemical Biology (VICB), Molecular Design and Synthesis Center (MDSC), Vanderbilt University, Nashville, TN 37232-0412. Flow Cytometry experiments were performed in the VMC Flow Cytometry Shared Resource with the assistance of Olivia X. Murfield. The VMC Flow Cytometry Shared Resource is supported by the Vanderbilt Ingram Cancer Center (P30 CA68485) and the Vanderbilt Digestive Disease Research Center (DK058404).

## Author Contributions

Conceptualization, S.L., K.R., and M.A..; methodology, S.L., K.R., M.S., N.M., J.M., S.M., and MA; investigation, S.L., J.M., A.A., Y-P-P, E.P., S.B., S.M.; resources, M.A., S.M., N.M.; writing – original draft, S.L.; writing – review and editing; S.L. and M.A.; funding acquisition, M.A. and S.L.; supervision, MA.

## Figure Legends

**Supplemental Figure 1. Comparison of PAR-CLIP and PAR-dCLIP RNA recovery.** (A) Autoradiograph of urea-PAGE-resolved RNA from IFIT1 PAR-CLIP and PAR-dCLIP, prepared as in Figure 1D.

**Supplemental Figure 2. IFIT1 overexpression and binding-site motif.** (A) Immunoblot of IFIT1 (56 kDa) in WT, *IFIT1*_KO_ and IFIT1 OE THP-1s, untreated or after 16 h cGAMP and/or doxycycline treatment. Left, anti-IFIT1; right, anti-HA; bottom, β-actin (42 kDa), loading control.

(B) Most significant motif from STREME de novo discovery on mRNA binding sites (n = 5,168) against random-window region-matched background sequences: KUGRW (E = 5 × 10⁻¹⁸; present in 2,524 sites).

**Supplemental Figure 3. Characterization of *IFIT1* CRISPR knockout THP-1 cells.** (A) Genomic PCR across the IFIT1 target site in nontargeting control (NTC) and knockout cells. The knockout amplicon is shifted by a 123 bp in-frame deletion carried by approximately 90% of alleles (Supplemental Table 9). Both images are single lanes of the same gel.

(B) Top, schematic of the WT and knockout *IFIT1* alleles at the Cas9 target site. Blue and orange mark the sequences flanking the 123 bp deletion (GRCh38). Bottom, Sanger traces of the knockout amplicon read with forward and reverse primers; the reverse read is shown reverse-complemented. Dashed line, the deletion junction. Shading matches the schematic.

**Supplemental Figure 4. Translational efficiency by binding region among Uncoupled and Coupled bound mRNAs.** (A) TE log₂FC of Uncoupled bound mRNAs by binding region: intron-bound (n = 63), exon-bound (n = 24) and those bound at both an intron and exon (n = 3), compared with all unbound (n = 8,302) and category-matched Uncoupled unbound mRNAs (n = 519). Uncoupled intron-bound vs all unbound: 0.023 vs 0.006, Wilcoxon p = 0.39; KS p = 6.8 × 10⁻⁹; Fligner p = 3.4 × 10⁻³⁹. Uncoupled intron-bound vs matched unbound: 0.023 vs 0.038, Wilcoxon p = 0.46; KS p = 0.079; Fligner p = 0.10. Uncoupled exon-bound vs all unbound: 0.080 vs 0.006, Wilcoxon p = 0.15; KS p = 6.9 × 10⁻³; Fligner p = 7.9 × 10⁻¹⁸. Uncoupled exon-bound vs matched unbound: 0.080 vs 0.038, Wilcoxon p = 0.86; KS p = 0.66; Fligner p = 0.14. mRNAs bound at both an intron and exon did not differ from either reference; full statistics are in Supplemental Table 8.

(B) TE log₂FC of Uncoupled bound mRNAs by mRNA region: 5′UTR (n = 12), CDS (n = 5), 3′UTR (n = 6) and more than one region (n = 4), compared with all unbound (n = 8,302) and category-matched Uncoupled unbound mRNAs (n = 519). Uncoupled 5′UTR-bound vs all unbound: −0.080 vs 0.006, Wilcoxon p = 0.58; KS p = 0.051; Fligner p = 2.0 × 10⁻⁹. Uncoupled 5′UTR-bound vs matched unbound: −0.080 vs 0.038, Wilcoxon p = 0.45; KS p = 0.45; Fligner p = 0.45. Uncoupled CDS-bound vs all unbound: 0.316 vs 0.006, Wilcoxon p = 0.094; KS p = 0.094; Fligner p = 5.5 × 10⁻³. Uncoupled CDS-bound vs matched unbound: 0.316 vs 0.038, Wilcoxon p = 0.74; KS p = 0.74; Fligner p = 0.74. Uncoupled 3′UTR-bound vs all unbound: 0.164 vs 0.006, Wilcoxon p = 0.19; KS p = 0.065; Fligner p = 1.4 × 10⁻¹¹. Uncoupled 3′UTR-bound vs matched unbound: 0.164 vs 0.038, Wilcoxon p = 0.37; KS p = 0.33; Fligner p = 0.012. mRNAs bound in more than one region did not differ from either reference; full statistics are in Supplemental Table 8.

(C) TE log₂FC of Coupled bound mRNAs by mRNA region: 5′UTR (n = 70), CDS (n = 20), 3′UTR (n = 27) and more than one region (n = 36), compared with all unbound (n = 8,302) and category-matched Coupled unbound mRNAs (n = 1,749). Intron-only mRNAs (n = 270) are shown in Figure 3G. No region differed from either reference; full statistics are in Supplemental Table 8.

**Supplemental Figure 5. RNA abundance of RNA-only bound mRNAs.** (A) Cumulative distribution of RNA log₂FC for RNA-only bound (n = 456) and RNA-only unbound mRNAs (n = 1,542), with all significant mRNAs (n = 4,170), all bound mRNAs (n = 879) and all unbound mRNAs (n = 3,291) for reference. RNA-only bound vs all unbound: −0.005 vs −0.086, Wilcoxon p = 4.6 × 10⁻³; KS p = 1.9 × 10⁻⁸; Fligner p = 6.1 × 10⁻¹¹. RNA-only bound vs category-matched unbound (inset box plot, Y axis: RNA abundance log_2_FC.): −0.005 vs 0.020, Wilcoxon p = 0.65; KS p = 0.35; Fligner p = 0.98. RNA-only unbound vs all unbound: 0.020 vs −0.086, Wilcoxon p = 1.8 × 10⁻⁸; KS p = 4.7 × 10⁻¹⁸; Fligner p = 4.1 × 10⁻³⁰.

All p values are from two-sided Kolmogorov–Smirnov (KS), Wilcoxon rank-sum and Fligner–Killeen tests, Benjamini–Hochberg (BH)-adjusted across the three tests within each comparison. One, two or three asterisks indicate the number of tests passing BH-significance (p < 0.05). Box plots show the interquartile range with the line at the mean; whiskers extend to 1.5 × IQR. Full statistics are in Supplemental Table 8.

**Supplemental Figure 6. Pre-mRNA and mature mRNA changes underlying the EISA ratio.** Exon-intron split analysis (EISA) of *IFIT1*_KO_ versus WT RNA-seq, as in Figure 5.

(A) Δintron (light blue), Δexon (dark blue) and Δexon − Δintron (gray) for unbound mRNAs (reference), all bound mRNAs and each binding region across all mRNAs with EISA values. Group sizes as in Figure 5B. Each box is compared with the unbound box of the same metric. Δexon − Δintron — Bound with an mRNA region vs all unbound: 0.079 vs 0.044, Wilcoxon p = 2.8 × 10⁻⁸; KS p = 2.2 × 10⁻⁸; Fligner p = 4.9 × 10⁻⁷. Δexon − Δintron — Intron-bound vs all unbound: 0.075 vs 0.044, Wilcoxon p = 3.8 × 10⁻⁷; KS p = 6.8 × 10⁻⁸; Fligner p = 0.021. Δexon – Δintron — 5′UTR-bound vs all unbound: 0.061 vs 0.044, Wilcoxon p = 0.43; KS p = 0.061; Fligner p = 5.1 × 10⁻⁷. Δexon − Δintron — Bound in more than one region vs all unbound: 0.122 vs 0.044, Wilcoxon p = 3.4 × 10⁻⁴; KS p = 4.6 × 10⁻⁴; Fligner p = 1.9 × 10⁻⁴. Δintron — Bound with an mRNA region vs all unbound: −0.175 vs −0.102, Wilcoxon p = 1.5 × 10⁻¹²; KS p = 1.0 × 10⁻¹⁵; Fligner p = 3.4 × 10⁻¹⁹. Δintron — Intron-bound vs all unbound: −0.175 vs −0.102, Wilcoxon p = 8.5 × 10⁻⁹; KS p = 4.1 × 10⁻¹⁰; Fligner p = 1.3 × 10⁻¹³. Δintron — 5′UTR-bound vs all unbound: −0.165 vs −0.102, Wilcoxon p = 3.7 × 10⁻³; KS p = 3.6 × 10⁻⁴; Fligner p = 3.0 × 10⁻⁵. Δintron — Bound in more than one region vs all unbound: −0.218 vs −0.102, Wilcoxon p = 1.2 × 10⁻⁵; KS p = 6.2 × 10⁻⁷; Fligner p = 6.2 × 10⁻⁷. Δexon — Bound with an mRNA region vs all unbound: −0.096 vs −0.058, Wilcoxon p = 1.6 × 10⁻⁵; KS p = 2.4 × 10⁻¹⁰; Fligner p = 8.3 × 10⁻²⁶. Δexon — Intron-bound vs all unbound: −0.101 vs −0.058, Wilcoxon p = 1.3 × 10⁻⁴; KS p = 2.2 × 10⁻⁸; Fligner p = 2.9 × 10⁻¹⁷. Δexon — 5′UTR-bound vs all unbound: −0.103 vs −0.058, Wilcoxon p = 0.071; KS p = 0.038; Fligner p = 5.9 × 10⁻⁷. Δexon — Bound in more than one region vs all unbound: −0.096 vs −0.058, Wilcoxon p = 0.026; KS p = 9.2 × 10⁻⁴; Fligner p = 3.4 × 10⁻¹⁰. CDS- and 3′UTR-bound mRNAs did not differ from the unbound box of any metric; full statistics are in Supplemental Table 8.

(B) Δintron (pre-mRNA) for the three bound groups in Figure 5C, each shown with the all unbound reference of its own analysis set (black) and its category-matched unbound reference (light gray). Group sizes and references as in Figure 5C. Coupled intron-bound vs all unbound: −0.418 vs −0.169, Wilcoxon p = 3.9 × 10⁻⁹; KS p = 7.7 × 10⁻¹⁰; Fligner p = 0.45. Coupled intron-bound vs matched unbound: −0.418 vs −0.269, Wilcoxon p = 3.2 × 10⁻³; KS p = 3.2 × 10⁻³; Fligner p = 0.11. RNA-only 5′UTR-bound vs all unbound: −0.168 vs −0.169, Wilcoxon p > 0.99; KS p = 0.17; Fligner p = 0.014. RNA-only 5′UTR-bound vs matched unbound: −0.168 vs −0.054, Wilcoxon p = 0.12; KS p = 0.12; Fligner p = 0.53. Translationally regulated 5′UTR-bound vs all unbound: −0.374 vs −0.088, Wilcoxon p = 6.1 × 10⁻⁶; KS p = 1.3 × 10⁻⁷; Fligner p = 9.8 × 10⁻⁷. Translationally regulated 5′UTR-bound vs matched unbound: −0.374 vs −0.221, Wilcoxon p = 0.078; KS p = 0.078; Fligner p = 0.96. Coupled unbound vs all unbound: −0.269 vs −0.169, Wilcoxon p = 8.8 × 10⁻⁷; KS p = 4.3 × 10⁻⁹; Fligner p = 2.6 × 10⁻⁸. RNA-only unbound vs all unbound: −0.054 vs −0.169, Wilcoxon p = 5.8 × 10⁻⁸; KS p = 2.2 × 10⁻¹¹; Fligner p = 1.4 × 10⁻¹⁹. Translationally regulated unbound vs all unbound: −0.221 vs −0.088, Wilcoxon p = 1.6 × 10⁻¹⁹; KS p = 6.6 × 10⁻⁵⁴; Fligner p = 4.1 × 10⁻¹⁰⁹.

(C) Cumulative distribution of Δintron (pre-mRNA) for the groups in Figure 5D. Statistics as in (B).

(D) Δexon (mature mRNA) for the groups in (B), shown the same way. Coupled intron-bound vs all unbound: −0.333 vs −0.118, Wilcoxon p = 1.2 × 10⁻⁶; KS p = 2.3 × 10⁻⁷; Fligner p = 0.89. Coupled intron-bound vs matched unbound: −0.333 vs −0.219, Wilcoxon p = 0.059; KS p = 0.013; Fligner p = 0.030. RNA-only 5′UTR-bound vs all unbound: −0.158 vs −0.118, Wilcoxon p = 0.86; KS p = 0.34; Fligner p = 0.016. RNA-only 5′UTR-bound vs matched unbound: −0.158 vs 0.000, Wilcoxon p = 0.068; KS p = 0.068; Fligner p = 0.67. Translationally regulated 5′UTR-bound vs all unbound: −0.319 vs −0.042, Wilcoxon p = 5.0 × 10⁻⁶; KS p = 5.2 × 10⁻⁹; Fligner p = 1.6 × 10⁻⁸. Translationally regulated 5′UTR-bound vs matched unbound: −0.319 vs −0.167, Wilcoxon p = 0.079; KS p = 0.079; Fligner p = 0.87. Coupled unbound vs all unbound: −0.219 vs

−0.118, Wilcoxon p = 5.6 × 10⁻⁷; KS p = 2.8 × 10⁻¹²; Fligner p = 1.2 × 10⁻⁹. RNA-only unbound vs all unbound: 0.000 vs −0.118, Wilcoxon p = 3.3 × 10⁻⁸; KS p = 2.9 × 10⁻¹⁵; Fligner p = 9.6 × 10⁻²³. Translationally regulated unbound vs all unbound: −0.167 vs −0.042, Wilcoxon p = 2.2 × 10⁻¹⁵; KS p = 5.7 × 10⁻⁷⁷; Fligner p = 1.1 × 10⁻¹⁷³.

(E) Cumulative distribution of Δexon (mature mRNA) for the groups in Figure 5D. Statistics as in (D).

All p values are from two-sided Kolmogorov–Smirnov (KS), Wilcoxon rank-sum and Fligner–Killeen tests, Benjamini–Hochberg (BH)-adjusted across the three tests within each comparison. One, two or three asterisks indicate the number of tests passing BH-significance (p < 0.05). Box plots show the interquartile range with the line at the mean; whiskers extend to 1.5 × IQR. Full statistics are in Supplemental Table 8.

**Supplemental Table 1. PAR-dCLIP read and binding-site summary.** Read and binding-site counts at each processing step for two concatenated biological replicates of IFIT1 PAR-dCLIP (PARpipe2 v0.2; GRCh38, GENCODE v45 basic): raw reads, reads passing adapter trimming and length filtering, collapsed reads, reads mapped to binding-site clusters, clusters, annotated clusters and transcripts, and binding sites and transcripts retained after filtering for non-negative T-to-C conversion specificity. Each percentage is relative to the step named in the denominator column.

**Supplemental Table 2. IFIT1 binding sites and bound transcripts by RNA biotype.** Counts of PAR-dCLIP binding sites and bound transcripts in each GENCODE biotype, with percentages of the totals (10,037 sites; 7,632 transcripts).

**Supplemental Table 3. Intron and exon distribution of mRNA binding sites and bound mRNAs.** Counts of binding sites and bound transcripts in introns, exons, or both, with percentages of the totals (5,168 sites; 3,402 transcripts). The intron-and-exon row applies to transcripts only. Three sites, in three transcripts, had no mRNA region annotation and are excluded.

**Supplemental Table 4. IFIT1 exonic binding by mRNA region.** Counts of binding sites and bound transcripts in the 5′UTR, CDS and 3′UTR, with percentages of the totals (1,570 sites; 1,267 transcripts). The “more-than-one-region” row applies to transcripts only.

**Supplemental Table 5. Nucleotide composition of IFIT1 binding sites.** Composition of all 5,171 T-C filtered mRNA binding sites compared with the remainder of the same region of the same gene, with all PAR-dCLIP clusters masked; reported per site, per gene, and summarized within each region. GC is given with and without uridine, alongside the individual A, C, G and U fractions. p values are from paired Wilcoxon tests at the gene level, Benjamini–Hochberg-adjusted across the six site categories within each metric. Fourteen genes had no background sequence (16 intronic and 4 5′UTR sites) and are excluded from the summary tests but kept in the per-site and per-gene sheets; binding sites annotated to more than one mRNA region are counted in each.

**Supplemental Table 6. De novo motif discovery in IFIT1 binding sites.** STREME (MEME Suite) motifs identified in mRNA (n = 5,168), lncRNA (n = 2,163) and repetitive-element (n = 2,579) binding sites against random-window region-matched and dinucleotide-shuffled backgrounds, with E values and site counts, and KUGRW motif frequency across RNA types, mRNA regions and binding-site count categories.

**Supplemental Table 7. Gene ontology enrichment for Figures 2F and 4G**. Fig 2F GO: every significant term (BH-adjusted p ≤ 0.05) for PAR-dCLIP-identified mRNAs bound exclusively in the 5′UTR or CDS, from length-corrected enrichment against an expressed-mRNA background (goseq) and/or enrichment against all T-C filtered PAR-dCLIP-bound mRNAs (enrichGO). Fig 4G GO: every significant term for each group of mRNAs with significant RNA abundance changes, by category, binding status, binding region and direction of RNA change, against all detected protein-coding mRNAs, with the terms shown in Figure 4G marked (enrichGO).

**Supplemental Table 8. Statistics for all comparisons in Figures 3–5 and Supplemental Figures 4–6.** Every population comparison underlying Figures 3, 4 and 5 and Supplemental Figures 4, 5 and 6. Query and reference populations are reported alongside their defining criteria, n and mean for each, and Kolmogorov–Smirnov, Wilcoxon rank-sum and Fligner–Killeen p values, Benjamini–Hochberg-adjusted across the three tests within each comparison. The Figure panel column lists the figure panel associated with the comparison.

**Supplemental Table 9. *IFIT1* allele composition in CRISPR knockout and wild-type THP-1 cells.** Proportion of frameshift, in-frame and intact *IFIT1* alleles at the Cas9 target site in each of two biological replicates per genotype. Proportions sum to 1 within each replicate.

**Supplemental Table 10. Combined PAR-dCLIP, ribosome profiling, RNA-seq and EISA data.** PAR-dCLIP binding sites, ribosome profiling, RNA-seq, and EISA results were combined into a single table. The table has two data sheets: sheet one, one row per T-C filtered binding site (PAR-dCLIP only); sheet two, one row per transcript with the PAR-dCLIP values collapsed per transcript and comma-separated where a transcript carries more than one site. A Notes sheet defines every column. NA means the transcript was not measured in that assay, or the field does not apply to that entry type.

