## Supplemental Figures for "IFIT1 Binds Cellular RNAs at Introns and 5′UTRs with Distinct Effects on RNA Abundance and Translation"

### Supplemental Figure 1

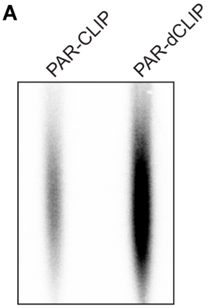



### Supplemental Figure 2

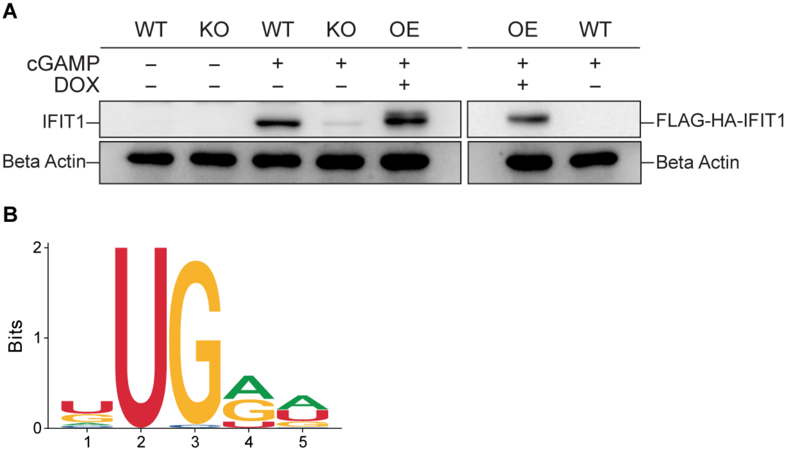



### Supplemental Figure 3

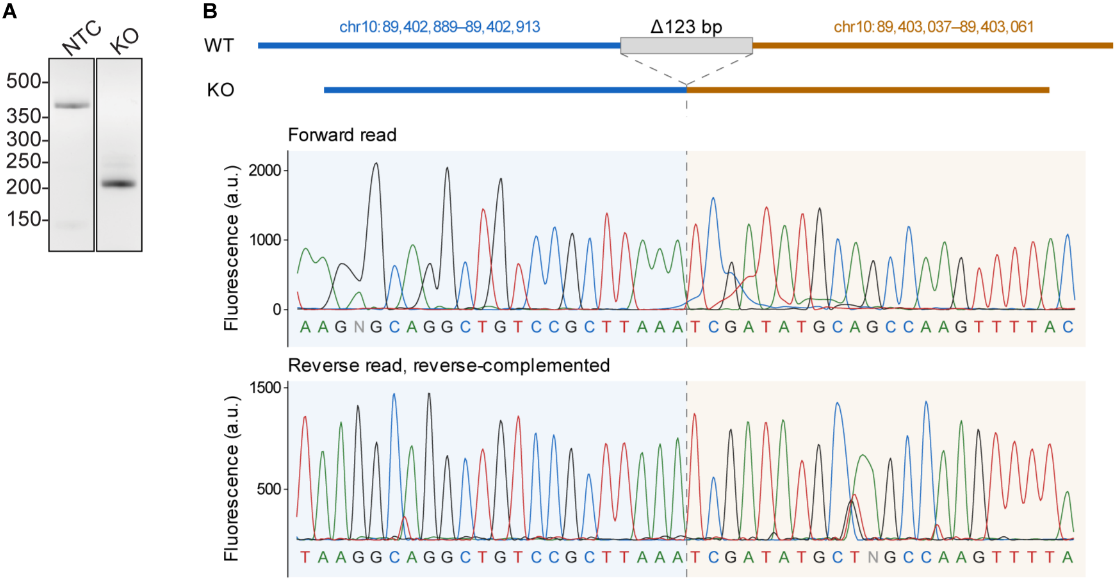

### Supplemental Figure 4

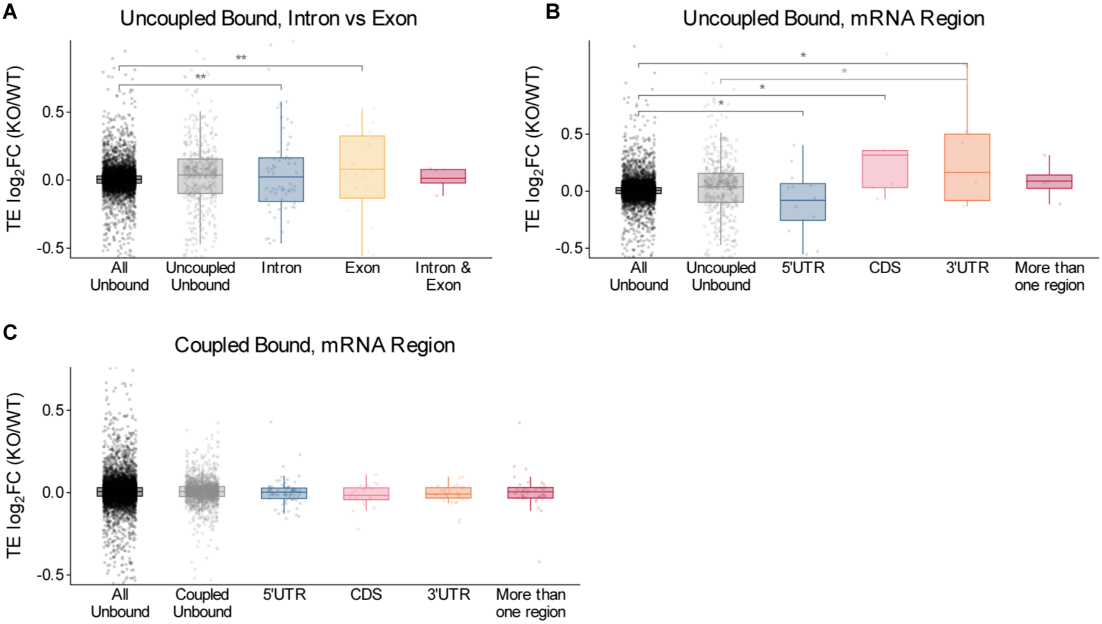


### Supplemental Figure 5

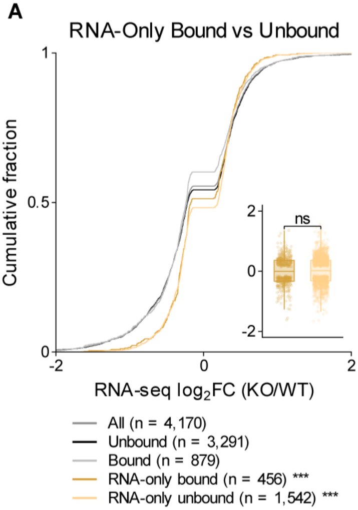

### Supplemental Figure 6

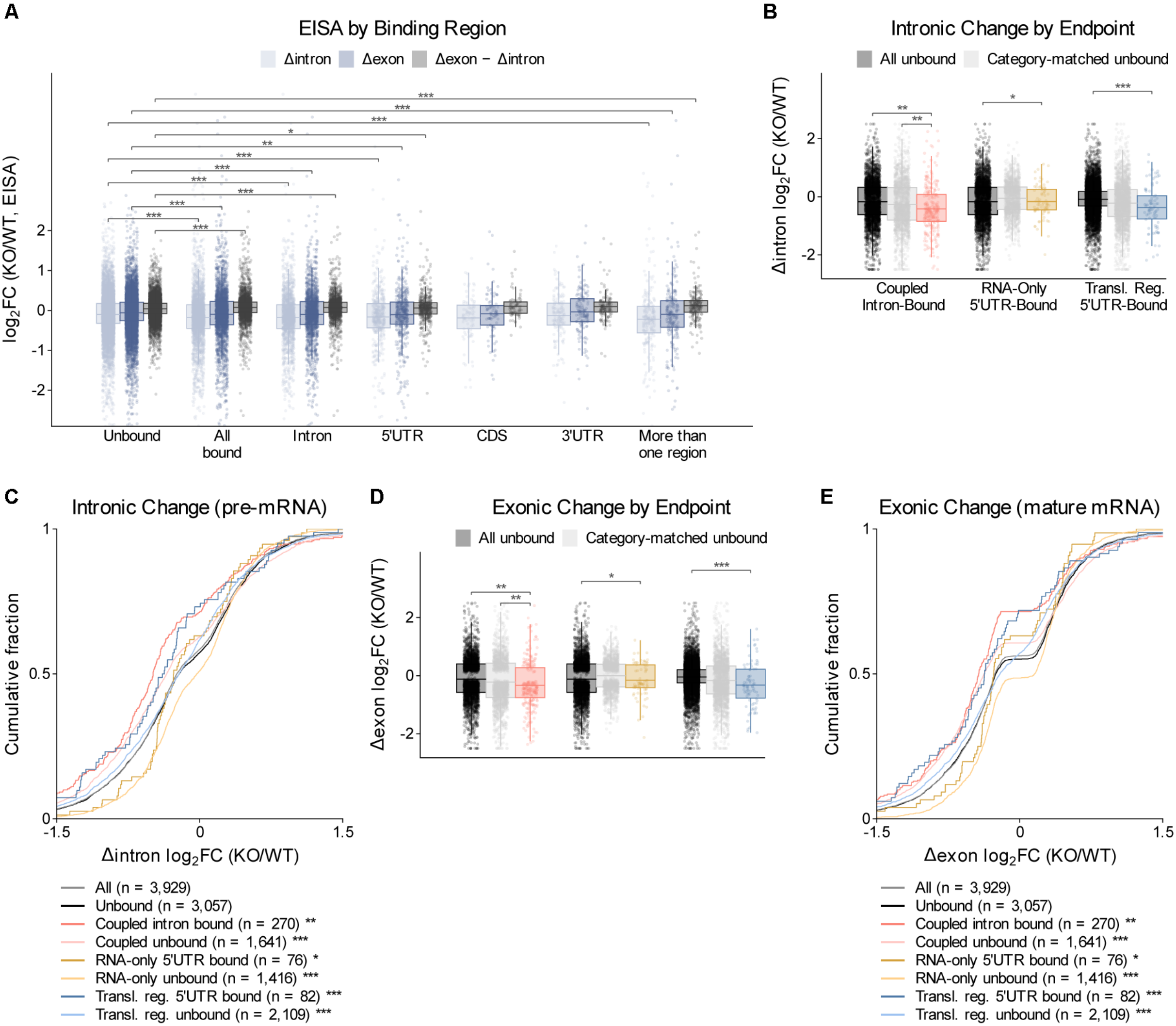
